# A hierarchical intra-family transcriptional network of NAC transcription factors behind grape berry ripening

**DOI:** 10.64898/2026.12.18.775181

**Authors:** Alessandra Amato, Chiara Foresti, Antonio Santiago, Matteo Calgaro, Zeno Guardini, Oscar Bellon, Chiara Fattorini, Erica D’Incà, Carmen Martín-Pizarro, María Florencia Perrotti, David Pose, Chen Zhang, Luca Dall’Osto, Nicola Vitulo, José Tomás Matus, Sara Zenoni

## Abstract

**Background:** The onset of fruit ripening represents a major developmental transition characterized by extensive transcriptional and metabolic reprogramming that determines fruit texture, color, flavor, and aroma. In grapevine (*Vitis vinifera* L.), rising temperatures due to global warming advance ripening onset and reshape berry physiology, emphasizing the need to resolve transcriptional regulatory circuits controlling this transition. NAC transcription factors constitute a prominent component, with NAC33, NAC60, and NAC03 implicated in cooperative regulation of ripening-related processes, and NAC61 linked to later stages. Additional NAC genes are specifically induced during berry ripening, yet their network connectivity remains largely unexplored.

**Results:** We investigate twelve berry-specific NAC genes as candidate regulators driving large-scale transcriptome reprogramming during grapevine development. By integrating gene regulatory network inference based on co-expression, homologous overexpression, cistrome mapping by DNA affinity purification sequencing, and complementary molecular approaches, we dissect intra-family regulatory interactions associated with non-climacteric fruit ripening. Temporal expression profiles across early- and late-ripening cultivars identified NAC60 and NAC18 as candidate regulators of ripening initiation. Transient overexpression of these genes in strawberry fruit accelerated achene pigmentation and induced ripening-associated marker genes. NAC18 overexpression was additionally associated with increased soluble sugar content in this heterologous system.

**Conclusions:** Our results define a NAC-centered transcriptional network as a candidate core regulatory module controlling the onset of grape berry ripening. The proposed intra-family hierarchy represents the most complete description of the transcriptional and physical relationships among grapevine NAC TFs.

## Background

Grape berry ripening is a complex and irreversible developmental process that determines the quality attributes of grapevine (*Vitis vinifera* L.) berries and, consequently, the organoleptic properties of grape-derived products. Berry growth follows a characteristic double sigmoid and is accompanied by profound metabolic, physiological, and transcriptional reprogramming. Ripening progression is tightly coordinated by endogenous hormone signaling pathways [1–4] and is strongly modulated by environmental factors, including water availability, nutrient supply, light exposure, and temperature [5–7]. Ongoing climate variability is negatively impacting grape ripening by advancing harvest dates with significant consequences for yield, unbalanced berry composition, and wine quality [8, 9]. Short-term viticultural and enological strategies, such as canopy management [10, 11], wine chemistry adjustments, relocation of grape-growing regions [9, 12], and the development of new climate-adapted cultivars [13, 14], remain insufficient to fully counteract these impacts, highlighting the need for a deeper molecular understanding of ripening control.

The expansion of grapevine genetic resources in recent decades has provided valuable tools for studying and describing the molecular events underlying berry ripening, for example, with the availability of diverse cultivars displaying contrasting ripening behaviors. Combined with developmental series spanning multiple stages of berry maturation and the integration of multi-omics approaches, these resources have enabled detailed characterization of gene expression and physiological changes associated with ripening progression. However, despite these advances, the regulatory mechanisms governing the initiation and coordination of berry ripening remain largely unresolved. Gene co-expression network analyses applied to large-scale transcriptomic datasets have enabled the identification of putative regulators of berry ripening, including multiple transcription factors (TFs) from the bHLH, MYB, zinc finger, LOB, WRKY and NAC members [15–21]. Among these, increasing attention has focused on NAC (NAM/ATAF/CUC) TFs whose NAC11, NAC13, NAC33, and NAC60 members have been described as ‘switch genes’ [15,16].

NAC33 and NAC60 have been functionally characterized as key regulators of the vegetative-to-mature organ phase transition by analyzing transgenic grapevine plants [22, 23]. Both factors promote chlorophyll (Chl) degradation and the repression of photosynthesis by directly activating the expression of *STAY-GREEN 1* (SGR1), while also contributing to the termination of organ growth. In addition, NAC60 regulates the expression of *MYBA1* and *MYB14*, major regulators of anthocyanin and stilbene biosynthesis, respectively [22, 23]. Moreover, NAC60 and NAC03, an ortholog of the tomato ripening regulator SlNOR [24], can rescue the ripening-defective phenotype of the tomato *nor* mutant when ectopically expressed, inducing ethylene biosynthesis and lycopene accumulation [23].

NACs constitute a large, plant-specific TF family involved in a broad range of developmental and physiological processes, including embryogenesis, senescence and fruit ripening [25–27], as well as responses to biotic [28, 29] and abiotic [30, 31] stresses. Regulative roles of NACs have been demonstrated in ripening of both climacteric (i.e., tomato, banana, peach, apple and kiwifruit) [24, 32–35] and non-climacteric (i.e. strawberry and citrus) [36, 37] fruits. Their regulatory activity is finely modulated at multiple levels, including post-transcriptional regulation via microRNA-mediated cleavage [38, 39] and post-translational modifications [40]. NAC TFs can act as either positive or negative regulators and often regulate their own expression as well as that of other NAC family members, resulting in complex regulatory circuits. Such networks have been described in diverse biological contexts, including leaf senescence [41], secondary cell wall development [42, 43], seed germination [44], fruit ripening [45] and the integration of abiotic and biotic stress responses (reviewed in Han et al [46]).

In grapevine, recent evidence supports the existence of intricate NAC–NAC interaction networks during berry ripening. NAC61 self-regulates and physically interacts with NAC60 to form heterodimers that enhance the activation of *NAC61* itself and *MYB14* [47]. Additionally, NAC60 interacts with NAC03 to potentiate the activation of *MYBA1* and *NAC33*, while NAC33 can heterodimerize with NAC03 to enhance *SGR1* activation [23]. This evidence strongly suggests that a coordinated NAC-centered regulatory network underlies the orchestration of grape berry ripening.

Here we investigated transcriptional and physical interactions among a subgroup of twelve NACs, all of which display high expression during berry ripening. Using an integrative approach combining transient overexpression assays, DNA affinity purification sequencing, combinatorial dual-luciferase reporter assays, and reanalysis of public transcriptomic datasets, we reconstructed the hierarchical organization of these NACs within a temporal and functional regulatory framework. Our results reveal a division of labor within this subgroup, with some NACs primarily associated with the regulation of the developmental transition into ripening, while others are linked to later ripening stages. Notably, our data identify NAC18 and NAC60 as early-acting players that may function as master factors activating downstream *NAC* expression throughout grape berry ripening.

## Results

### Definition of berry ripening-associated NAC members

To infer functional relationships across the complete grapevine *NAC* TFs family (74 members), we constructed a tissue-independent aggregate gene co-expression network (AggGCN) using more than 2,700 available RNA-Seq libraries derived from 131 experiments (i.e., BioProjects; **Data Set S1**). Network clustering identified ten distinct expression clusters (**Fig. 1a**). Cluster 2 resulted enriched for *NAC* genes predominantly or exclusively expressed during berry ripening comprising five *NAC* genes previously proposed as key regulators of berry ripening: *NAC03* (*Vitvi10g00437*), *NAC33* (*Vitvi19g01484*), and *NAC60* (*Vitvi08g01843*) [22, 23], as well as *NAC11* (*Vitvi14g01985*) and *NAC13* (*Vitvi02g00673*) [15, 16].

**Fig. 1.**
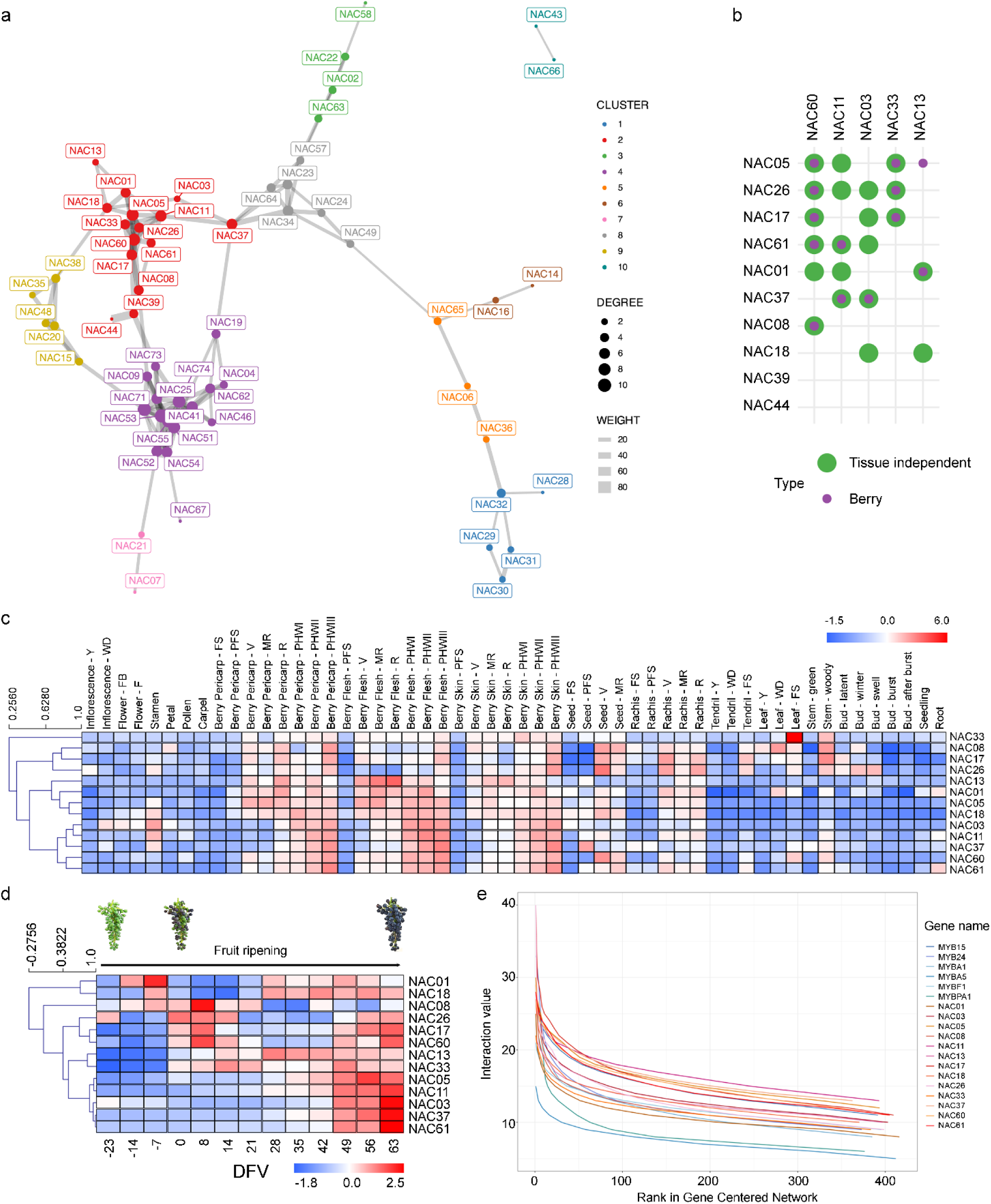
*NAC* gene co-expression and expression analyses. **a** Tissue-independent (TI) gene co-expression network of the 74 NAC family members according to the Vit*Viz* platform (https://plantaeviz.tomsbiolab.com/plantaeviz2/vitviz). Ten clusters are identified, and each node represents a *NAC* gene colored according to its cluster membership. Each node size is computed as the degree of the node (i.e., the number of its adjacent *NACs*). The frequency of co-expression was used as the edge weight. **b** Adjacency matrix between key players in grapevine berry ripening regulation (NAC03, NAC33, NAC60, NAC11, and NAC13) and the other *NAC* genes in cluster 2 of the co-expression network in Fig. 1a. Each cell indicates the presence of a co-expression link between two NACs in the TI network (green) and/or in the berry-specific network (purple). **c** Expression pattern of the identified ripening-associated *NAC* genes in grapevine organs throughout development. The data were retrieved from the atlas transcriptomic dataset of cv. ‘Corvina’ (Fasoli et al., 2012). The heatmap and the HCL analysis were obtained by processing the gene-row normalized data by using the MeV software (https://sourceforge.net/projects/mev-tm4). Y, young; WD, well developed; FB, flowering begins; F, flowering; FS, fruit set; PFS, post-fruit set; V, véraison; MR, mid-ripening; R, ripening; PHWI, post-harvest withering stage I; PHWII, post-harvest withering stage II; PHWIII, post-harvest withering stage III. **d** Expression pattern of the identified ripening-associated *NAC* genes in grape fruit collected from fruit set to maturity in the 2014 growing season. The data were retrieved from a transcriptomic dataset of cv. ‘Cabernet Sauvignon’ (Fasoli et al., 2018). The heatmap and the HCL analysis were obtained by processing the gene-row normalized data by using the MeV software (https://sourceforge.net/projects/mev-tm4). DFV, days from veraison. **e** Analysis of interactions frequencies among the 13 ripening-associated NAC and several well-characterized MYB transcription factors using berry-specific co-expression datasets (https://plantaeviz.tomsbiolab.com/plantaeviz2/vitviz).

To further refine NACs associated with berry ripening, we generated and explored a berry-specific gene co-expression network (GCN) built from 1,615 RNA-seq runs corresponding to 67 BioProjects (**Data Set S2).** Within this network, *NAC01* (*Vitvi01g01722*)*, NAC05* (*Vitvi17g00622*), *NAC08* (*Vitvi18g00250*)*, NAC17* (*Vitvi19g00270*)*, NAC18* (*Vitvi19g00271*), *NAC26* (*Vitvi01g01038*)*, NAC37* (*Vitvi10g00505*), and *NAC61* (*Vitvi08g01841*) displayed node degree values ranging from 2 and 6 and showed high correlation coefficients with the five previously characterized ripening-associated NACs. In contrast, *NAC39* (*Vitvi07g01929*) and *NAC44* (*Vitvi06g01638*) exhibited weaker correlations and/or lower node degree values (**Fig. 1b** and **Data Set S2**). Based on these analyses, we defined a group of 13 *NAC* genes, comprising the five previously characterized regulators and the eight most highly correlated members, as “berry ripening-associated NACs”.

All selected *NACs* exhibited a progressive increase in gene expression throughout berry pericarp ripening (**Fig. 1c**). As previously reported, *NAC33* also showed high expression levels in senescing leaves, whereas *NAC08, NAC17,* and *NAC26* were characterized by a peculiar higher expression in seeds than in pericarp starting at veraison. A more detailed inspection of pericarp-specific expression profiles using a high-resolution developmental transcriptomic survey [17] revealed distinct temporal activation patterns among the selected NACs. *NAC08*, *NAC13, NAC17, NAC26, NAC33,* and *NAC60* were activated very early at veraison, whereas *NAC03, NAC05, NAC11, NAC37,* and *NAC61* showed induction later during ripening. In contrast, *NAC01* and *NAC18* displayed a bimodal expression pattern, with an initial induction between –14 and –7 days from veraison (DFV) and a second peak at approximately 28 DFV (**Fig. 1d** and **Additional File 1: Fig. S1**)

Analysis of interactions frequencies among the 13 *NAC* using berry-specific co-expression datasets revealed broadly similar distributions, with maximum interaction values ranging from 40 (for *NAC17* and *NAC26*) and 25 (for *NAC08*) (**Fig. 1e**). Comparison with well-characterized MYB TFs involved in the regulation of specialized metabolism during berry ripening showed that NACs generally exhibited higher interaction frequencies (**Fig. 1e**). This observation suggests that the selected NACs may occupy higher hierarchical positions within the regulatory architecture governing berry ripening.

### Cistrome investigation of grape berry ripening-associated NACs

To investigate NAC-mediated transcriptional regulation, we performed DNA affinity purification sequencing (DAP-seq) to identify genome-wide binding sites of berry ripening–associated NACs. For NAC03, NAC33, NAC60, and NAC61 we used published DAP-seq datasets [23, 47]. The remaining NACs were newly profiled in this study, passed quality control criteria and retained for downstream analyses, with the exception of NAC08, which was excluded due to insufficient data quality **(Data Set S3)**. Analysis of peak genomic distribution revealed a strong enrichment in proximal regulatory regions, defined as –2.5kb upstream to +800bp after the transcription start site (TSS) (**Fig. 2a**). Detailed binding site distributions for individual NACs are provided in **Additional File 1: Fig. S2**. To examine similarities among NAC cistromes, we calculated pairwise correlations based on peak scores in shared binding events at both the genome-wide level and within proximal regulatory regions (**Fig. 2b)**. With the exception of NAC37, the remaining NACs clustered into two major groups. For each NAC, we identified the top most significantly enriched binding motif. NACs displaying high correlation values in the pairwise analysis recognized highly similar flanking sequences surrounding the conserved core motif TTGC(G/T)T, as identified using RSAT (**Fig. 2c**). These results were independently validated using MEME-ChIP, which yielded consistent motif enrichment patterns (**Fig. 2d**). In contrast, NAC37 preferentially bounds a distinct motif (TATCTT), consistent with its divergent position in the correlation matrix.

**Fig. 2.**
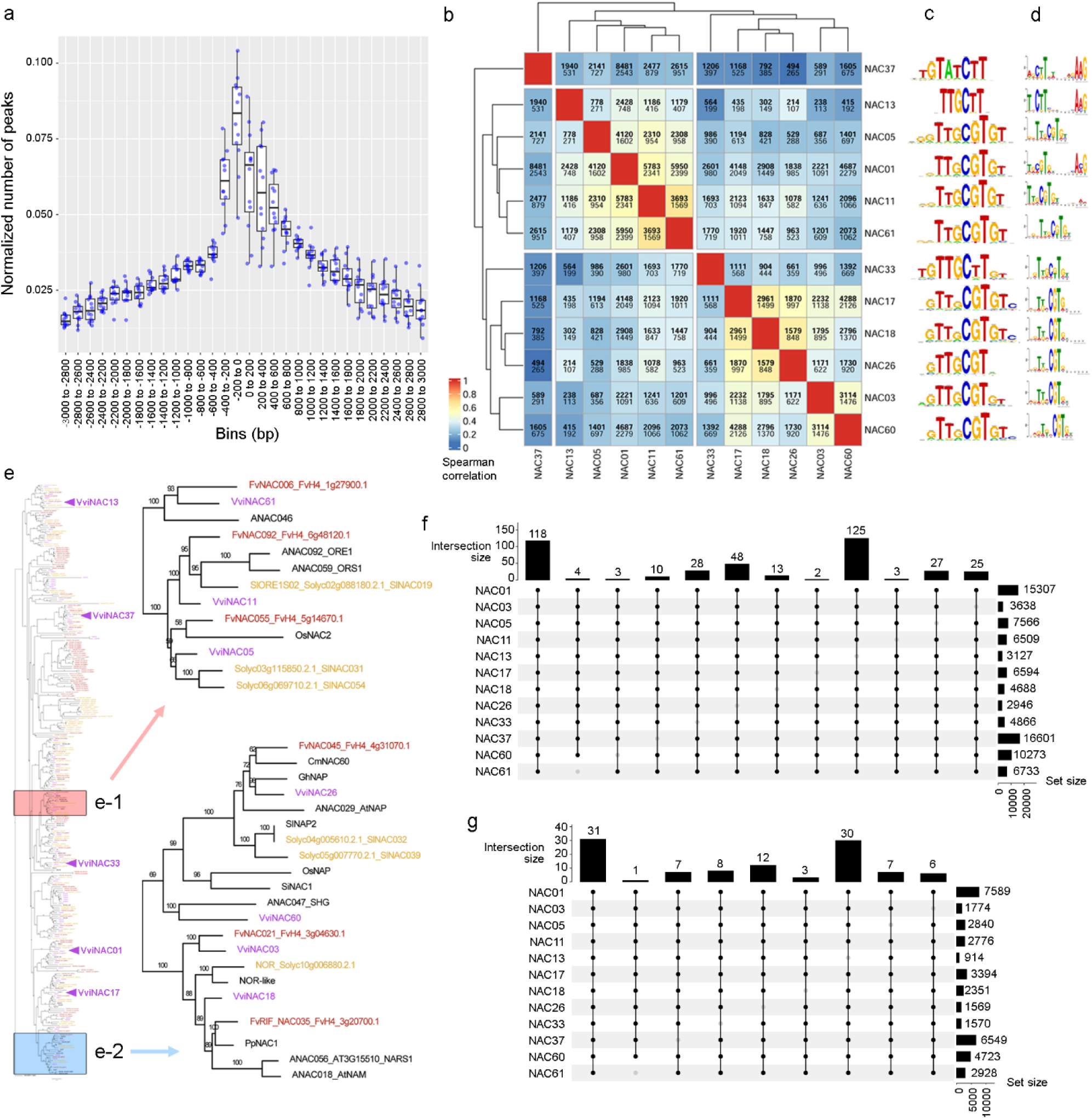
DAP-seq analyses of grape berry ripening-associated NACs. **a** Genomic distribution of all the DNA-binding events with respect to their position from the transcription start site (TSS) of their assigned genes. **b** Heatmap showing pairwise comparisons among ripening-associated NAC transcription factors based on DAP-seq peak data. The color of each tile represents the Spearman correlation between peak score values. The bold number in each cell indicates the total number of shared peaks, while the number in plain font indicates the number of shared peaks within the proximal regulatory region (–2.5 kb to +800 bp from the transcription start site). Rows and columns were hierarchically clustered using average linkage to group NACs with similar binding profiles. **c-d** *De novo* forward binding motif obtained from the inspection of the top 600 scoring peaks of all the NACs libraries using the RSAT (**c**) and the MEME-Chip (**d**) softwares. **e** Phylogenetic tree of NAC proteins of Grapevine (purple), Tomato (yellow), Strawberry (red) and other species (black). High resolution tree is visible in the **Additional File 2**. **f-g** Up-set plot representing the number of genes bound (horizontal bars on the right) identified genome-wide (**f**) and in their proximal promoter region (**g**). Intersection analyses for all-possible 11 NAC combinations are also reported (vertical bars on the top).

The first cistromic clade comprised NAC01, NAC05, NAC11, NAC13 and NAC61. Notably, NAC05, NAC11 and NAC61 share a late activation profile during berry ripening and cluster together in the NAC phylogenetic tree (**Fig. 2e; Additional File 2**). The second clade included NAC03, NAC17, NAC18, NAC26, NAC33 and NAC60. Several members of this group, including NAC03, NAC18, and NAC60, exhibited similar temporal patterns and grouped within the same phylogenetic clade **(Fig. 2e).**

Across the twelve NACs analyzed, a total of 23,661 bound genes were identified genome-wide (**Data Set S4**), and intersection analysis revealed that 118 genes were commonly recognized (**Fig. 2f** and **Data Set S4**). Examination of all-possible 11 NAC combinations indicated that certain NACs, such as NAC13 and NAC26, display more specific target repertoires (**Fig. 2f** and **Data Set S4).** In contrast, removal of NAC01, NAC11, NAC17 or NAC60 resulted in a marked reduction in the number of commonly recognized bound genes. When the analysis was restricted to proximal regulatory regions, this trend was even more pronounced, with no genes commonly recognized in the absence of NAC01, NAC11, NAC17, or NAC60 (**Fig. 2g** and **Data Set S4)**.

### Berry ripening-associated NACs differently mediate chlorophyll degradation by targeting *SGR1*

To investigate the regulatory impact of the twelve berry ripening-associated NAC TFs on the grapevine transcriptome, we performed GO enrichment analysis on putative target genes identified at genome-wide level (**Additional File 1: Fig. S3**) and within proximal regulatory regions (**Fig. 3a; Data Set S5)**. Genes recognized within proximal regulatory regions showed a general enrichment for terms related to ‘RNA biosynthesis’ and ‘transcriptional regulation’. Enrichment for processes associated with ‘protein homeostasis’ and ‘protein modification’ was also observed for most NACs, except for NAC13 and NAC33. Additional enriched biological processes included ‘cell wall organization’, ‘solute transport’, ‘external stimuli response’, and ‘phytohormone action’. Notably, for NAC18, a specific enrichment for ‘chromatin organization’ was found, accounting for the binding of several genes encoding SNF2 domain-containing proteins, including RAD54 (*Vitvi03g00493*) and DRD1 (*Vitvi03g00003*) (**Fig. 3; Data Set S5)**. In accordance with phylogenetic relationships and the cistrome-based clades defined by pairwise correlation analysis (**Fig. 2b**), NAC18-NAC26 and NAC60-NAC17 pairs showed partially overlapping sets of enriched biological processes.

**Fig 3.**
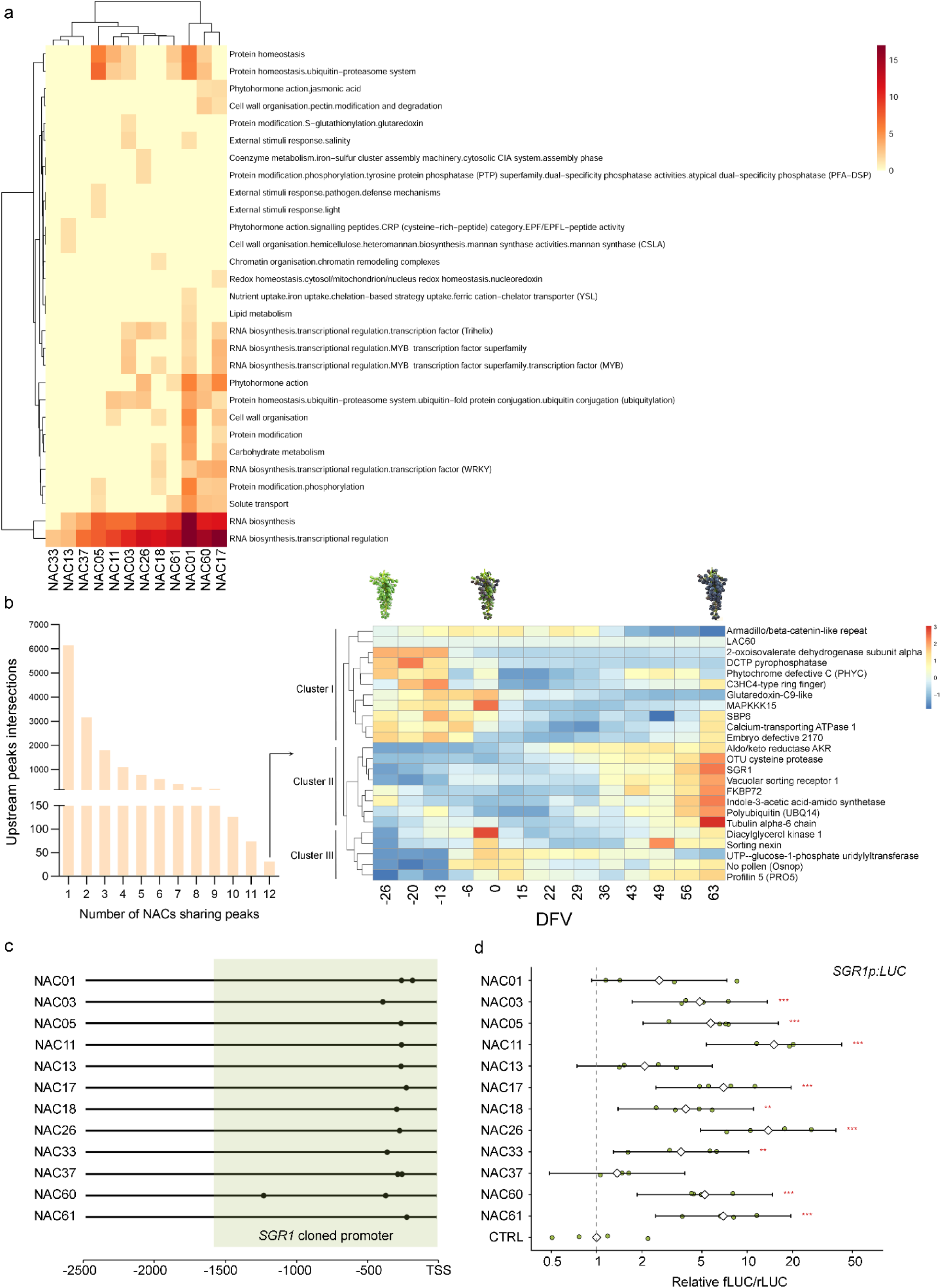
Insights into grape berry ripening-associated NACs candidate target genes. **a** Functional enrichment analysis of genes bound in their proximal regulatory region (from −2.5kb to +800bp from the transcription star site, TSS) by at least one of the ripening-associated NAC. **b** Details of the upstream peaks intersections. The bar chart reports the number of NACs sharing peaks in the −2.5kb<TTS<+800bp region. The heatmap shows a clusterization of the 24 functionally annotated genes putatively targeted by all the NACs, according to their expression profile in cv. ‘Cabernet Sauvignon’ berries collected from fruit set to maturity in the 2013 growing season (https://plantaeviz.tomsbiolab.com/vitviz/berry_atlas/). DFV, days from veraison. **c** Overview of the position of all the single NAC DNA-binding events delimited between −2.5 kb and the TSS of *SGR1* upstream genomic region. The green box highlights that all the identified peaks are covered by the length of the *VviSGR1* cloned promoter. **d** *SGR1* promoter activation by the ripening-associated NACs tested by DLRA in infiltrated *N. benthamiana* leaves. Four independent biological replicates were analyzed per treatment, each represented by the mean of three leaf-disc measurements. Green symbols show biological-replicate means adjusted for experimental day and expressed relative to the geometric mean of the adjusted CTRL observations. White diamonds indicate model-estimated geometric fold changes in fLUC/rLUC relative to CTRL, and horizontal lines indicate 95% confidence intervals. Treatments were compared with CTRL using two-sided Dunnett-adjusted contrasts. The x-axis is displayed on a logarithmic scale. Red asterisks indicate *P < 0.05; **P < 0.01; ***P < 0.001.

Among the 14,687 genes targeted within proximal regulatory regions by at least one of the selected NACs, 31 genes were commonly recognized by all twelve NACs, while 6,154 were uniquely targeted by a single NAC (**Fig. 3b** and **Data Set S6**). Expression profiling of the 24 functionally annotated genes commonly recognized by all NACs across berry development revealed three distinct expression patterns: (i) high expression during the berry formation phase followed by downregulation, (ii) low expression during early development with induction after veraison, and (iii) a sharp expression peak at veraison (**Fig. 3b**). Genes downregulated after the vegetative phase included the squamosa promoter-binding protein (SBP6; *Vitvi05g00376*), previously implicated in the control of chlorophyll accumulation [48], a calcium-transporting ATPase 1 (*Vitvi06g00386*), a zinc-finger (*Vitvi03g01095*) and a glutaredoxin (*Vitvi10g00508*). In contrast, genes induced after veraison, included an Indole-3-acetic acid-amido synthetase (*Vitvi19g00369*) involved in auxin sequestration, a tubulin alpha-6 chain (*Vitvi19g00369*), a polyubiquitin (*Vitvi19g00434*), an aldo/keto reductase (*Vitvi05g01334*), a vacuolar sorting receptor 1 (*Vitvi08g00865*) and the *SGR1* gene (*Vitvi02g00429*). Among genes belonging to Cluster III and thus showing a peak of expression at veraison, we highlighted a UTP-glucose 1 phosphate uridylyl transferase (*Vitvi04g01633*).

We proposed a focus on the *SGR1* promoter, for which direct activation by NAC33 and NAC60 has previously been demonstrated [23]. Binding landscape analysis revealed that all twelve NACs displayed at least one binding peak within the *SGR1* proximal regulatory region, between –393 and –225 bp relative to the TSS; NAC01 exhibited an additional binding peak at −185 bp, NAC37 displayed two binding peaks within the –225 to –393 bp region, and NAC60 showed a second binding peak at –1.232 bp (**Fig. 3c** and **Data Set S3).** Dual-Luciferase Reporter Assay (DLRA) demonstrated that NAC61, NAC60, NAC33, NAC26, NAC18, NAC17, NAC11, NAC05, NAC03 differed significantly in *SGR1* promoter activation relative to CTRL, whereas NAC37, NAC13, and NAC01 did not significantly increase the luciferase expression (**Fig. 3d**) The absence of significance does not imply absence of effect or real difference, and a possible role of these NACs in SGR1 regulation could not be therefore ruled out. To further investigate the contribution of the twelve NACs to chlorophyll degradation, possibly through *SGR1* activation, we analyzed *Nicotiana benthamiana* leaves agroinfiltrated with individual NACs expressed under the control of a 35S promoter. Leaf absorbance in the Q_Y_ transition, a proxy for chlorophyll (Chl) content *in vivo*, was monitored at 0, 24h, 48h, and 72h after infiltration. Leaves overexpressing *NAC05, NAC18, NAC26, NAC33 and NAC61*, displayed a significant reduction in leaf absorbance (**Fig. 4a**). Notably, NAC26 induced one of the highest level of *SGR1* expression and showed the earliest reduction in leaves absorbance, which was already significant at 48h post-infiltration compared with other *NAC*-overexpressing leaves. Phenotypic observations and pigment composition analyses performed at 72h were largely consistent with the DLRA and leaf absorbance data. Leaf de-greening was indeed clearly observed in leaves overexpressing *NAC05*, *NAC11*, *NAC17*, *NAC18*, *NAC26*, *NAC33*, *NAC60* and *NAC61* relative to controls vector at 72h (**Fig. 4b**). Leaves overexpressing *NAC60* and *NAC61* also displayed browning and necrotic regions, consistent with their involvement in senescence-related processes [23, 47]. To deeply investigate berry ripening-associated NACs roles in chlorophyll degradation, we quantified total Chl, as well as Chl *a* and Chl *b*, the Chl *a*-to-*b* ratio and the chlorophyll-to-carotenoid ratio at 72h (**Additional File 1: Fig. S4**). All these data have been collected in a heatmap generated using the NAC-to-CTRL ratios (**Fig. 4c**). The heatmap highlights two fairly complementary response patterns. NAC03, NAC05, NAC17, NAC18, NAC26 and NAC33 affected several pigment endpoints, consistently reducing total chlorophyll, chlorophyll *a*, and the chlorophyll-to-carotenoid ratio; NAC17, NAC18, and NAC26 also reduced the chlorophyll *a*-to-*b* ratio. NAC18 produced the strongest overall loss of chlorophyll. By contrast, NAC11, NAC13, NAC37, NAC60, and NAC61 showed more selective changes in pigment balance. In particular, NAC61 strongly reduced the chlorophyll *a*-to-*b* ratio without a significant reduction in total chlorophyll, whereas NAC37 significantly altered only the chlorophyll-to-carotenoid ratio. No significant change relative to CTRL was detected for any endpoint in NAC01.

**Fig 4.**
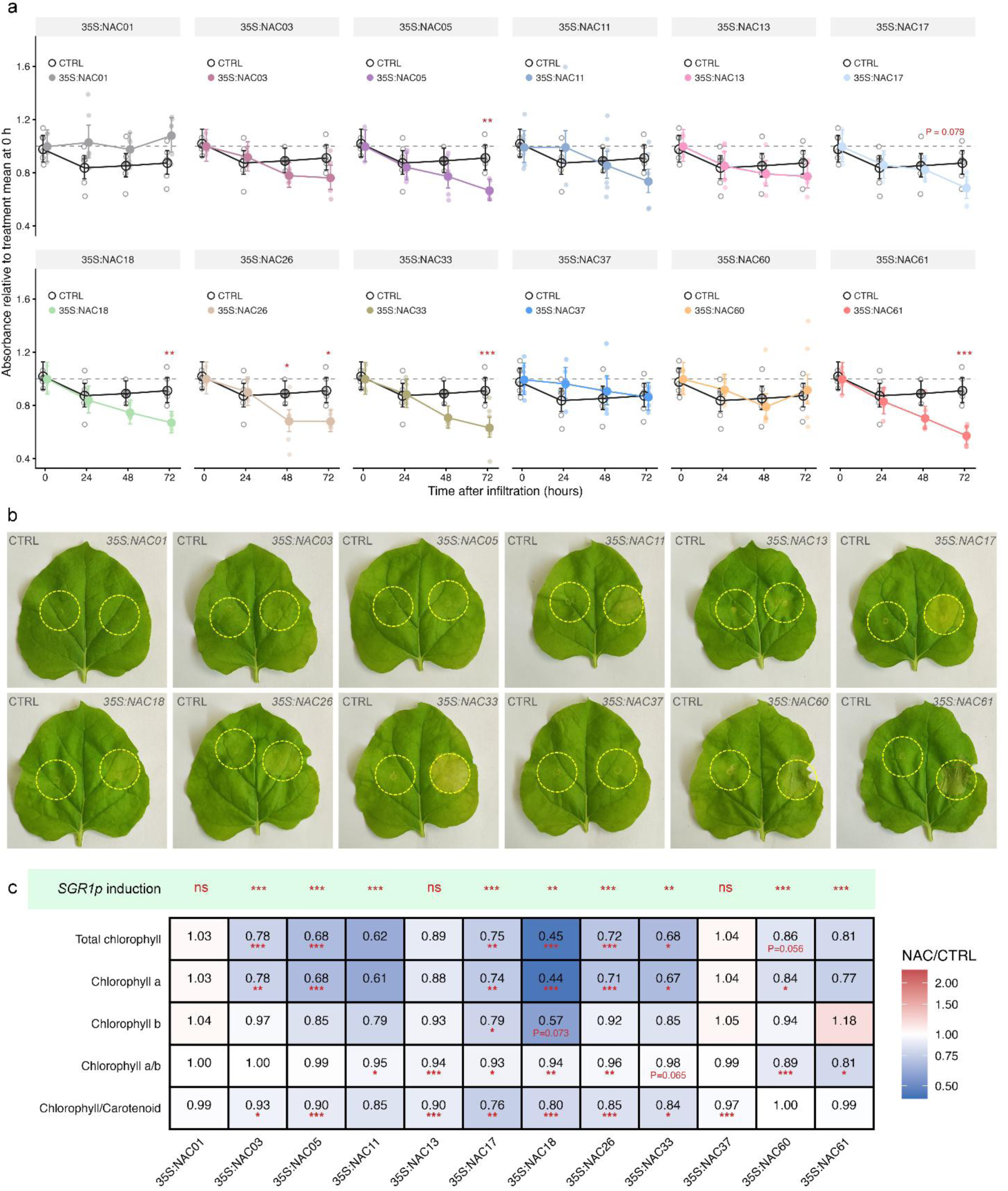
Ripening-associated NACs influence chlorophyll degradation. **a** Time course of the variation in the Q_Y_ absorption peak of *N. benthamiana* leaves infiltrated with either the control construct (CTRL) or constructs driving ectopic expression of NAC genes. Each panel compares one NAC with the contemporaneous experimental control. Leaf absorbance in the Q_Y_ transition was measured at 0, 24, 48, and 72 h after infiltration and expressed relative to the treatment- and experimental-session-specific mean at 0 h. Small symbols represent individual biological replicates (infiltrated leaves): open circles indicate CTRL and filled circles indicate the NAC treatment. Larger symbols show model-estimated geometric means and vertical lines indicate 95% confidence intervals. Log-transformed absorbance values were analyzed using a linear mixed-effects model containing experimental session, treatment, sampling time, and treatment-by-time interaction as fixed effects and leaf identity as a random intercept. **T**wo-sided NAC-versus-CTRL comparisons were adjusted using the multivariate-t method across a single family of 36 contrasts (12 NACs × three post-baseline sampling times: 24, 48, and 72 h). Red asterisks indicate *P < 0.05; **P < 0.01; ***P < 0.001. Adjusted P values are shown numerically when 0.05 <= P < 0.10. **b** Representative phenotype of *N. benthamiana* leaves infiltrated with control (CTRL) or NAC-expressing constructs, 72 hours after infiltration. **c** Summary heatmap of NAC effects on pigment composition. Columns represent NAC treatments and rows represent pigment endpoints measured 72 h after infiltration. Numbers show model-estimated NAC-to-CTRL ratios accounting for experimental session. Cell colors represent these ratios on a logarithmic scale: blue indicates ratios below 1 (NAC lower than CTRL), white indicates a ratio of 1, and red indicates ratios above 1 (NAC higher than CTRL). Red asterisks denote two-sided NAC-versus-CTRL comparisons adjusted by Holm’s method across the 12 NACs within each endpoint: *P < 0.05, **P < 0.01, and ***P < 0.001; adjusted P-values are reported numerically when 0.05 <= P < 0.10. On the top of the heatmap, we refer to statistical significance in *SGR1pro* induction reported in Fig. 3d (ns, not significant).

### Identification of NAC targets of berry ripening-associated NACs

To uncover transcriptional relationships among NAC TFs, we focused on the 53 NAC family members whose proximal regulatory regions were bound by at least one of the twelve berry ripening-associated NACs (**Additional File 1: Fig. S5a**). These candidate targets were further manually curated to retain only those with binding events located in promoter and 5’UTR regions (−2.5Kb to ATG), excluding binding sites within coding sequences. This filtering reduced the number of candidate NAC targets from 53 to 46. Among the 46 promoter/5’UTR-bound *NAC* genes, 14 were targeted only by a single NAC. Notably, the core of five *NAC* ripening regulators, together with *NAC18*, were either not targeted or were targeted less frequently than other berry ripening-associated *NACs*. For example, *NAC03*, *NAC13*, and *NAC33*, were exclusively recognized by NAC37, whereas *NAC60* was targeted by both NAC01 and NAC11. *NAC11* and *NAC18* were not detected among the promoter-bound NAC targets. Conversely, *NAC61* emerged as the most highly targeted, suggesting a central position within a NAC-centered regulatory network.

To assess whether promoter recognition translated into transcriptional activation, we performed DLRAs using a subset of NAC promoters that were highly targeted (bound by more than five NACs). We selected NAC61, NAC05, NAC37, NAC08, and NAC01 from the berry ripening-associated NAC group and included NAC20 (*Vitvi13g00698*) due to its consistent increase in expression over ripening (**Fig. 5a** and **Additional File 1: Fig. S5b**). Several statistically significant activations and repressions of the regulatory regions under investigation have been identified. Focusing on transcriptional activations, DLRA revealed that *NAC61* is significantly activated by NAC11, NAC33 and NAC37, and consistently with previous reports, also by NAC60 and NAC61 itself; *NAC20* is significantly activated by NAC33 and NAC61; *NAC05* is activated by NAC03, NAC18, and NAC60; *NAC37* is significantly activated by NAC13 and NAC33; *NAC08* is significantly activated by NAC01, NAC33, and NAC61; NAC01 is exclusively activated by NAC61 (**Fig. 5b**).

**Fig 5.**
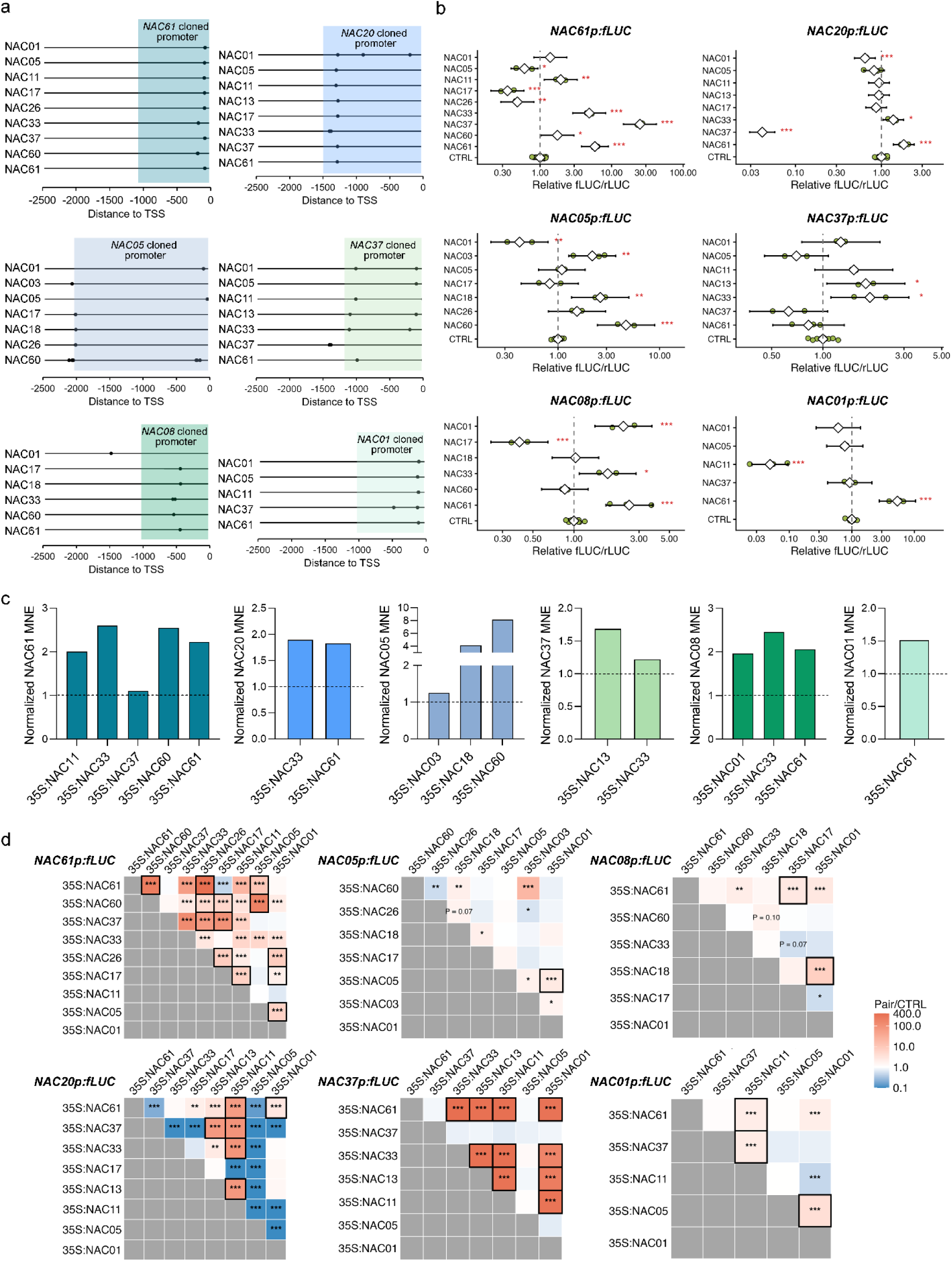
NAC targets of ripening-associated NACs. **a** Overview of the DNA-binding events delimited between −2.5 kb and the TSS of cloned NACs upstream genomic region. **b** NAC-dependent activation of NAC promoters in dual-luciferase reporter assays. Green points show independent biological-replicate means **a**djusted for experimental sessions and expressed relative to the geometric mean of the adjusted CTRL observations. Up to three technical measurements were averaged for each biological replicate. White diamonds show model-estimated geometric NAC-to-CTRL ratios, and horizontal lines show simultaneous 95% confidence intervals calculated on the log scale and back-transformed. The dashed line indicates a ratio of one, and the **x-**axis is logarithmic. Within each promoter, NAC treatments were compared with CTRL using a linear model containing experimental session and treatment as fixed effects, followed by two-sided Dunnett-adjusted contrasts. Red asterisks indicate *P < 0.05; **P < 0.01; ***P < 0.001. **c** RT-qPCR conducted in cv. Sultana grapevine plantlets overexpressing a single ripening-associated NAC of interest. Y-axis reports normalized gene expression values and induction fold changes in response to the ectopic expression of the *NACs* reported in the X-axis. To overcome the intrinsic variability of transient expression, leaf tissues from an independent plant were pooled into a single biological sample prior to RNA extraction. Each expression value corresponds to the mean of three technical replicates relative to the grapevine *UBIQUITIN1* (*UBI1*; *Vitvi16g01364*) internal control. **d** Pairwise activation of NAC promoters by ripening-associated NAC transcription factors. Each triangular heatmap shows model-estimated geometric pair-to-CTRL ratios in fLUC/rLUC, accounting for experimental session. Blue indicates lower promoter activity in the presence of the NAC pair than in CTRL (ratio < 1), white indicates equal activity (ratio = 1), and red indicates higher activity (ratio > 1). The same logarithmic color scale is used across all heatmaps. Grey cells represent duplicated combinations. Pair-versus-CTRL contrasts were calculated from promoter-specific log-scale models containing experimental session and treatment as fixed effects. P-values were adjusted by Dunnett’s method within each promoter. Solid black outlines identify synergistic promoter activation, requiring both a positive multiplicative interaction (interaction factor > 1 and Holm-adjusted P < 0.05; see Methods) and significant activation above CTRL (pair/CTRL > 1 and Dunnett-adjusted P < 0.05). Asterisks indicate *P < 0.05, **P < 0.01, and ***P < 0.001; adjusted P values are shown numerically when 0.05 <= P < 0.10. **A**sterisks and numerical P values refer to pair-versus-CTRL comparisons.

To preliminarily validate in planta the trans-activation relationships detected by DLRA, we conducted a representative experiment to test whether individual NACs could induce the expression of their candidate target NAC genes following transient overexpression in *Vitis vinifera* cv. ‘Sultana’ leaves (**Additional File 1: Fig. S6a**). The FC of target *NACs* in overexpressing leaves, compared with the control ones, is generally in line with the DLRAs results (**Fig. 5c**).

Moreover, we additionally tested the trans-activation of the *NAC33* and *NAC60* promoter regions by NACs predicted to bind them (i.e., *NAC33* promoter region by NAC37 and *NAC60* by NAC01 and NAC11; **Additional File 1: Fig. S5a**). According to DLRAs no significant activations were observed in all cases (**Additional File 1: Fig. S6b**) suggesting that NAC60 and NAC33 together with NAC18 and NAC11, occupy the highest hierarchical positions within the regulatory network.

### Synergistic interactions among berry ripening-associated NACs

To investigate synergistic interactions among NAC TFs, we tested the trans-activation of the promoter regions of the six selected targeted NACs using all pairwise combinations of berry ripening-associated NACs predicted to bind them (**Fig. 5d** and **Data Set S7**). First, we identified significant pair-versus-CTRL promoter activation for all pairs tested (**Fig. 5d**, cell with asterisks). In several cases, NACs that were unable to activate target promoters when expressed individually induced strong significant activation when combined with another ripening-associated NAC. Then, to define putative synergy relative to the corresponding individual NACs, an interaction factor (as described in the methods) has been applied. Combining positive interaction and significant activation above CTRL, we classified synergistic promoter activation for 13 of 36 pairs tested on NAC61p; 10 of 21 pairs tested on NAC37p; 6 of 28 pairs tested on NAC20p; 2 of 15 pairs tested on NAC08p; 1 of 21 pairs tested on NAC05p; 3 of 10 pairs tested on NAC01p (**Fig. 5d**, solid cell outline; **Data Set S8**). Of note, NAC61 exhibits synergistic activity with several partners: for instance, it interacts with NAC11 to activate three distinct targets (*NAC01*, *NAC20*, and *NAC37*), and cooperates with NAC05, NAC26, or NAC60 to activate its own promoter. Also, NAC05, which showed no activity when expressed alone, strongly activates the *NAC61* promoter when combined with NAC01, NAC60, or NAC61, and in combination with NAC01 it also activate the *NAC01* and *NAC05* promoters. Similarly, NAC37 significantly activated several targets when combined with NAC11, NAC13, NAC17, or NAC26.

To determine whether synergistic transcriptional activation was associated with physical interaction between NAC proteins, we performed bimolecular fluorescence complementation (BiFC) assays using grapevine protoplasts. Candidate NAC pairs were selected based on the proximity of their binding sites within target promoters, focusing on pairs with binding sites located within 20 bp of each other. A total of 20 NAC-NAC combinations were tested (**Data Set S8)**. Nuclear BiFC signals were detected for eight pairwise combinations (**Fig. 6a**), supporting the formation of heterodimers between specific NAC proteins. No signal was shown in negative controls tested in the same orientations used for the positive interaction, corroborating the specificity of the stated NAC-NAC interaction. Moreover, no signal was detected in 12 candidate interactions (**Data Set S8**) as well as in *ad-hoc* negative controls (nYFP-NAC61/NAC33-cYFP; nYFP-NAC05/NAC60-cYFP), reinforcing the specificity of the validated heterodimers. Also in these cases, the assays were performed with the same NAC orientation in respect to a certain YFP portion. By integrating the expression profiles of the ripening-associated NACs and NAC20, with reciprocal transcriptional and physical interactions, we set up a blueprint of a NAC-centered regulatory network (**Fig. 6b**). In our blueprint NAC60-NAC03 heterodimer can enhance the expression of *NAC05*, which in turns can form heterodimers with NAC01 to enhance the expression of *NAC61* and of both *NAC01* and *NAC05*, suggesting positive feedforward loops; NAC13-NAC33, NAC13-NAC11 and NAC01-NAC61 heterodimers can enhance the expression of *NAC37*; NAC26-NAC17 and NAC11-NAC17 heterodimers can enhance the expression of *NAC61* which can form heterodimers with NAC26 to reinforce its self-activation and with NAC11 to enhance the expression of *NAC37, NAC20* and reinforce its self-activation. Overall, the collected data enables us to identify two distinct heterodimer-driven hierarchies, namely NAC03-NAC60 and NAC17-NAC26. Of note, genes bound in their regulatory region by NAC03, are often also bound by NAC60 (1467 common candidate targets; **Data Set S6**) and most of the NAC26 binding sites are shared with NAC17 (1044 common genes; **Data Set S6**), suggesting a differentiation of the downstream regulated processes. Among genes specifically bound by only NAC03-NAC60, there are *MYBA1*, *MYBA2* and *MYBA6* (*Vitvi02g01019*, *Vitvi02g01015*, and *Vitvi14g00930* respectively), supporting a central role of this heterodimer in governing anthocyanin biosynthesis. On the other and, NAC17 and NAC26 solely bound several hormone-responsive genes such as the *PYL4 abscisic acid receptor* (*Vitvi13g00114;* **Data Set S6**). A deeper inspection of previous published dataset performed on grapevine plantlets cv. ‘Sultana’ leaves transiently overexpressing *bHLH75* or *WRKY19*, revealed a significant induction of *NAC17* and *NAC26*,but no alteration of *NAC03, NAC60* and *NAC18* expression was highlighted in comparison to the control plantlets [17]: this evidence further supports our proposed behavior, indicating the existence of different regulatory pathways for the two heterodimer-driven hierarchies.

**Fig 6.**
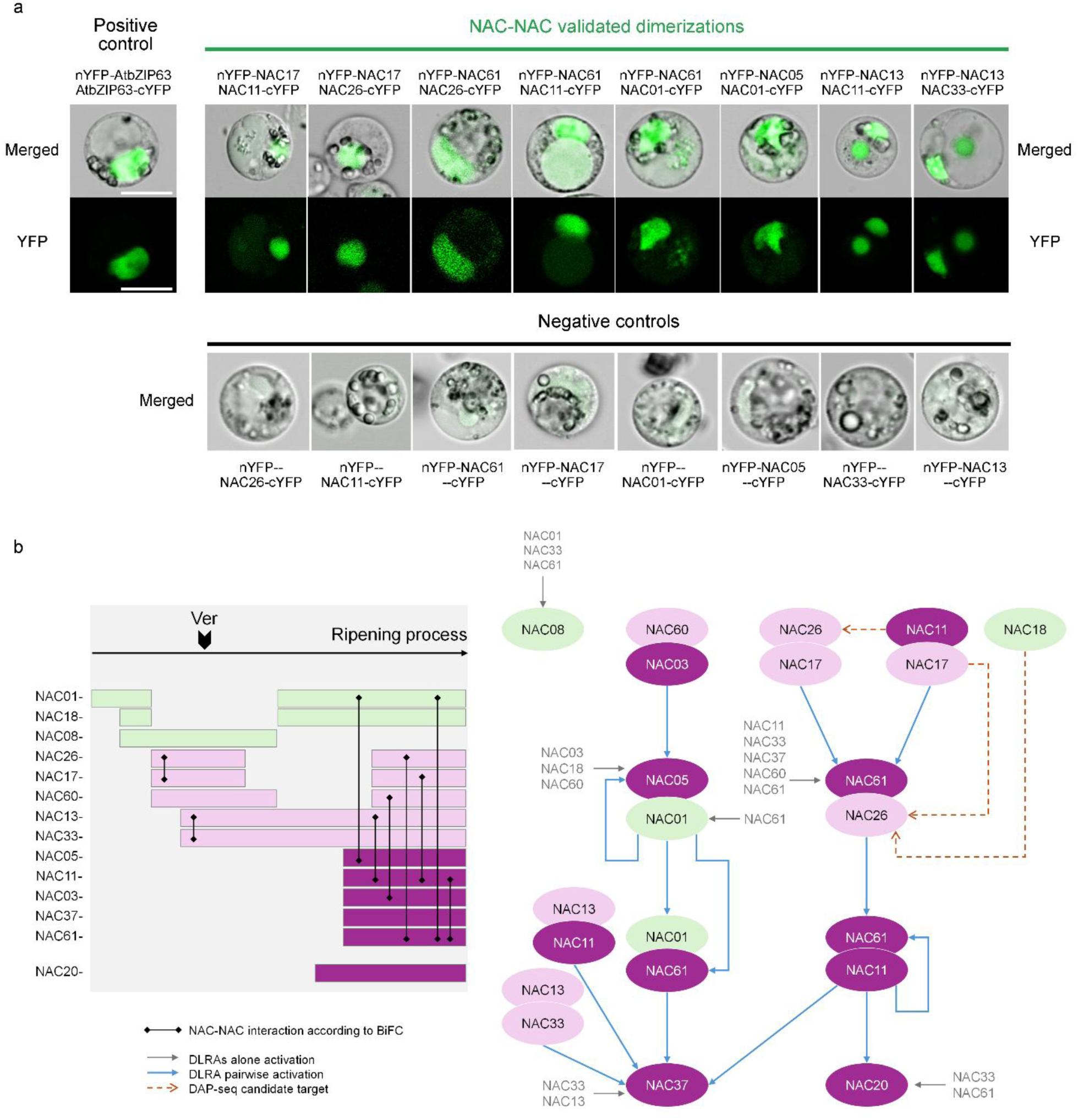
A hierarchical intra-family NAC-NAC network. **a** BiFC analysis showing NAC-NAC protein interactions and corresponding controls. Images are confocal laser scanning micrographs of grapevine protoplasts derived from cv. ‘Sultana’ embryogenic *callus*. The YFP signal was detected in the cell nucleus. All the images are to the same scale; bars, 10 μm. **b** Blueprint of the hierarchical intra-family NAC-NAC network defined by the integration of the ripening-related *NACs* expression profiles over berry ripening with reciprocal interactions. The expression profile (left panel) is summarized as a schematization of the data reported in Fig. 1d and Additional File 1: Fig. S5b. Color code distinguishes genes early expressed (light green), genes whose expression increases at the onset of ripening (pink), and genes expressed at latest stages (purple). NAC-NAC interactions validated by BiFC assay are visualized as vertical lines connecting the two NAC of interest. In the emerging network (right panel), validated alone and pairwise activations are reported as well as DAP-seq candidate targets.

### Temporal resolution and functional validation of early NAC regulators of ripening using strawberry

The use of publicly available transcriptomic datasets can provide a powerful framework to resolve spatiotemporal transcriptional regulation and uncover previously unrecognized roles of TFs during complex developmental transitions such as fruit ripening. A particularly informative system to dissect the temporal control of grape berry ripening is the comparative transcriptomic analysis of the closely related cultivars *Vitis vinifera* ‘Pinot Noir’ (PN) and its early-ripening variant ‘Pinot Noir Precoce’ (PNP)[20]. Reanalysis of this dataset in this study has proven instrumental for grouping the 13 berry ripening-associated *NACs* on the basis of their expression dynamics and differential behavior between PN and PNP. A first group, including *NAC05, NAC13, NAC17, NAC18, NAC33* and *NAC60*, shows a consistent delay in the sharp increase of expression one or two weeks before veraison in PN relative to PNP (**Fig. 7a** and **Additional File 1: Fig. S7a**). Notably, *NAC18* displayed the highest expression level in both backgrounds, indicating it as an early ripening initiation cue. A second group, comprising *NAC03*, *NAC08*, *NAC11*, *NAC26, NAC37* and *NAC61* shows lower overall expression and in some cases little or no difference between PN and PNP at veraison, with differential expression emerging only at later ripening stages (**Additional File 1: Fig. S7b)**. *NAC01* is the only one with the opposite tendency between PN and PNP (lower in the PNP) (**Additional File 1: Fig. S7c**), suggesting that it could act as a repressor. Consistently, very few NAC01-driven promoter induction has been demonstrated in all the analyses conducted, even though several *NACs* have been found to be possibly bound in their promoter region by NAC01. Of note, corroborating this hypothesis, we demonstrated that NAC01 reduces NAC-dependent promoter activation in DLRAs (**Additional File 1: Fig. S8**). Indeed, (1) the trans-activation of the *NAC61* and *NAC20* regulatory regions exerted by NAC11, NAC61 and NAC37, and by NAC05 and NAC011, respectively, is suppressed when NAC01 is co-infiltrated, and (2) NAC01 inhibits NAC11 and NAC05 activity on *SGR1pro* (**Additional File 1: Fig. S8**). NAC11 and NAC05 have been selected as partners based on the proximity of their binding sites to those of NAC01 within *SGR1* promoters

**Fig 7.**
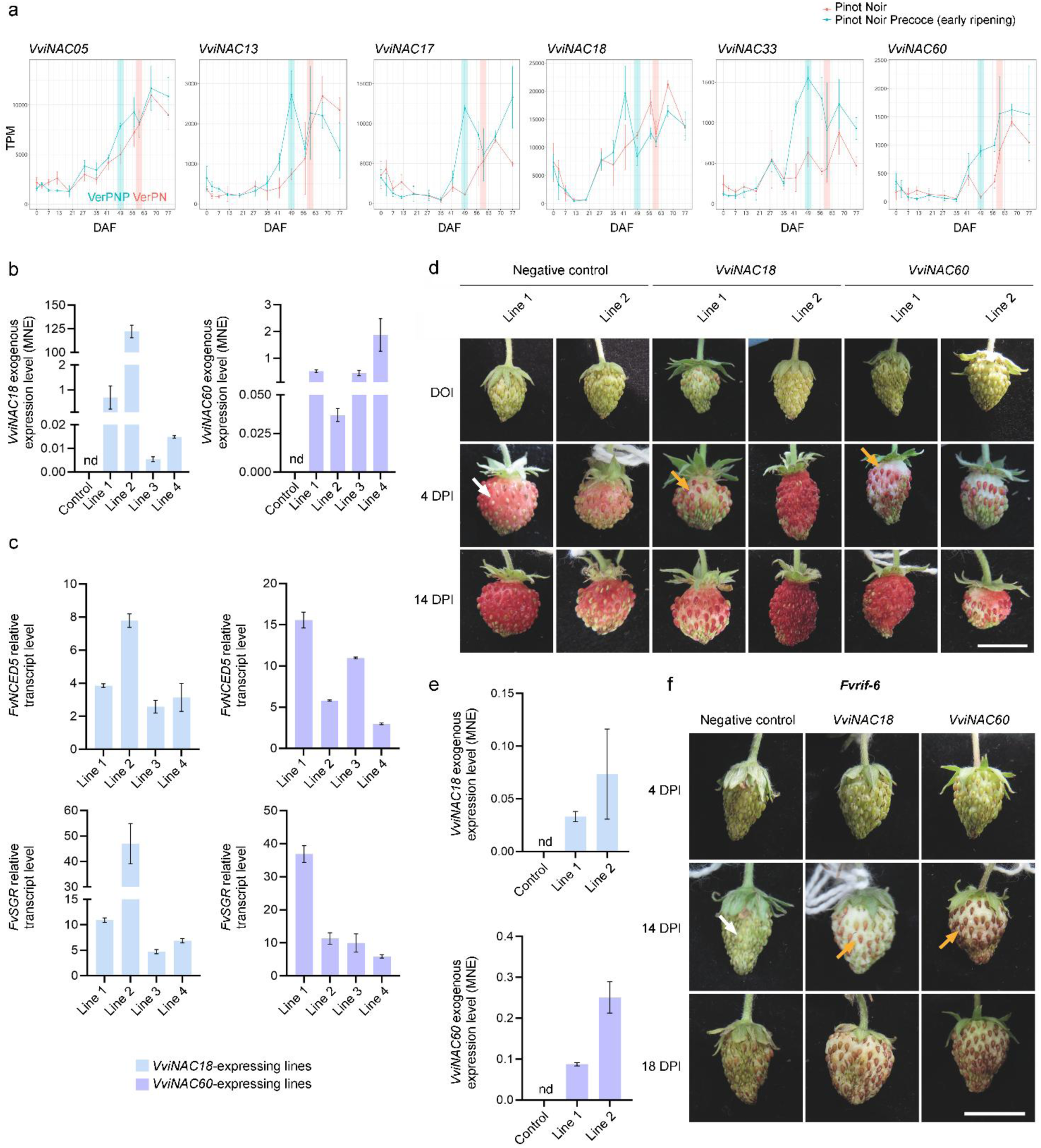
Temporal resolution and functional validation in strawberries. **a** Reanalysis of publicly available time-series transcriptomic data from cv. Pinot Noir (PN) and the early-ripening cv. Pinot Noir Precoce (PNP) (Theine et al., 2021). Based on expression dynamics and differential behavior between PN and PNP, NAC genes could be grouped into distinct temporal classes (**Additional File 1: Figure S7**). Panel a highlights the 2017 season expression pattern of the NAC members featured by a consistent delayed increase of expression before veraison in PN relative to PNP. The levels of expression are reported as Transcripts Per Million (TPM). **b-d** Transient overexpression assays in strawberry fruits at the green developmental stage. Constructs expressing *35S:VviNAC18*, *35S:VviNAC60*, or an empty vector were agroinfiltrated into fruits of *Fragaria vesca*. For both grapevine NACs, four independent lines overexpressing the transgene were obtained (**b**). The expression level of the transgene was detected by qRT-PCR and reported relative to a representative negative control. Each value corresponds to mean ± SD (*n* = 3; SD, standard deviation) relative to the *FvCHP1* internal control. **c** Expression level of the indicated genes in the *VviNAC18-* and *VviNAC60-*expressing lines. Relative gene expression levels were calculated using the ΔΔCt method, with *FvCHP1* used as the reference gene for normalization. Each value corresponds to mean ± SD (*n* = 3; SD, standard deviation). **d** Phenotype of representative control, *35S:VviNAC18* and *35S:VviNAC60* fruits. Phenotypic observations have been conducted at different days post infiltration (DPI). DOI, Day of the infiltration. **e-f** Constructs expressing *35S:VviNAC18*, *35S:VviNAC60*, or an empty vector were agroinfiltrated into fruits of *Fvrif-6* CRISPR/Cas9 knockout mutant (Li et al., 2023). Two lines expressing the transgene were obtained (**e**) and phenotypic observations have been conducted at different DPI (**f**).

To functionally validate the putative master role of NAC18 and compare it with NAC60, we performed transient overexpression assays in strawberry fruits at the green developmental stage. We focused on *NAC18* and *NAC60* because of their highest position in the NAC transcriptional hierarchy and because they belong to the same clade of the most important NACs involved in the fruit ripening control, with NAC18 being the closest homologue of the strawberry *RIF* in both the diploid woodland strawberry (*Fragaria vesca*, *FvRIF; FvNAC035*) and the commercial octoploid species (*F. × ananassa*, *FaRIF*) (**Fig. 2e-1**). Additionally, *NAC18* and *NAC60* show expression delay in PN compared to PNP, as highlighted for *MYBA1* (*Vitvi02g01019*) and TMT1 that are established NAC60 high-confidence targets (Additional file 1: Fig. S9a; Zenoni and Matus 2026), but also for the newly proposed NAC18 target genes RAD54 and DRD1 likely involved in chromatin organization (Additional file 1: Fig. S9b; Data Set S5).

FvRIF was recently established as a master regulator of non-climacteric fruit ripening, acting upstream of abscisic acid (ABA) accumulation and coordinating key ripening traits, including color development, softening, and extensive metabolic reprogramming during the white-to-red transition [37]. Constructs expressing *35S:VviNAC18*, *35S:VviNAC60*, or an empty vector were agroinfiltrated into fruits of *Fragaria vesca* and four independent overexpressing lines, characterized by different transgene expression levels, were selected for each infiltration (**Fig. 7b**). To determine whether the *VviNAC18* or *VviNAC60* ectopic expression implies the activation of key ripening associated markers in strawberry fruit, we monitored the expression of *FvNCED5,* a RIF target gene with central role as regulator of ABA biosynthesis, and of *STAY-GREEN* (*SGR1*), a gene directly bound by RIF and recently reported as a transcriptional target in strawberry [49]. Notably, the two *NAC* genes induced the upregulation of both *FvNCED5* and *FvSGR1,* generally proportional to the extent of the transgene expression (**Fig. 7c**). We chose two overexpressing lines (#1 and #2) for both NACs for phenotypic observations at different days post-infiltration (DPI). The overexpression of *VviNAC18* and *VviNAC60* resulted in an early red pigmentation of achenes compared with the empty vector, already visible at 4 DPI (**Fig 7d**). By 14 DPI, *NAC18*-overexpressing line 2 (with the highest transgene expression) displayed accelerated ripening-related changes, including receptacle overripening symptoms (i.e. turgor, cell wall breakdown; **Fig. 7d**). Constructs expressing *35S:VviNAC18*, *35S:VviNAC60*, or an empty vector were also agroinfiltrated into fruits of *Fvrif-6* CRISPR/Cas9 knockout mutant[37] to evaluate their ability to partially rescue ripening-associated traits in the *rif* mutant background (**Fig. 7c**). A clear advance in the achene’s pigmentation, as well as in receptacle development and de-greening, was observed in the grape *NAC*-expressing fruits.

To assess whether the earlier pigmentation of the achenes was accompanied by changes in sugar accumulation, we quantified glucose, fructose and sucrose in strawberry fruit. At 14DPI, soluble sugar content was higher in fruit transiently expressing VviNAC18 than in empty-vector controls. We observed no comparable increase in fruit expressing VviNAC60 (**Additional File 1: Table S1**). Together, these data newly identify NAC18 as one of the earliest and a highly responsive NAC TFs associated with the initiation of berry ripening.

## Discussion

NAC transcription factors have been widely implicated in fruit ripening; however, their role within the complex regulatory networks governing berry ripening has remained insufficiently defined, limiting our ability to predict and mitigate the effects of environmental factors on fruit quality at harvest.

In this study, we identified 13 NAC members, here termed “berry ripening-associated NACs”. Among these, *NAC01, NAC18, NAC60,* and *NAC33* are activated early at veraison, whereas *NAC03, NAC05, NAC11, NAC37*, and *NAC61* are activated later. Members of the late group exhibit higher interaction frequencies than early NACs, suggesting their involvement in more complex and coordinated regulatory processes. Notably, MYB TFs, known to regulate ripening-related pathways, show generally lower interaction frequencies than NACs, supporting the notion that NAC TFs function as primary regulators, while R2R3-MYBs typically govern downstream or specialized processes [46]. Consistent with this hierarchical model, NAC60 and NAC03 directly activate *MYBA1*, the central regulator of anthocyanin biosynthesis, while NAC60 and NAC61 activate *MYB14*, a key regulator of stilbenoid biosynthesis [23, 47]. Similar regulatory cascades have been described in other species, including strawberry [37], poplar [43], and Arabidopsis [50], supporting the conserved role of NAC TFs as upstream regulators of MYB-mediated programs.

NAC TFs are also known to regulate each other, forming hierarchical transcriptional cascades [27, 33, 34, 51]. Using DAP-seq, transcriptomic data, and DLRAs, we identified multiple transcriptional connections among berry ripening-associated NACs. In general, late-activated NACs are preferentially targeted by other NACs, suggesting that they act as integrators of upstream regulatory signals. Specifically, *NAC61* is directly activated by NAC11, NAC33, NAC37, NAC60, and itself; *NAC05* is activated by NAC60, NAC03, and NAC18; and *NAC37* is activated by NAC11 and NAC13. Moreover, NAC61 activates *NAC20, NAC08,* and *NAC01*, which in turn activates NAC08, indicating the presence of feed-forward regulatory loops. These results support a hierarchical network in which NAC33, NAC60, NAC18, NAC11, and NAC13 occupy top regulatory positions, whereas NAC05, NAC37, and NAC08 act as downstream components. NAC61 and NAC01 appear to function both as regulators and targets, suggesting hub-like roles within the network.

An additional layer of complexity arises from protein-protein interactions among NAC TFs [25, 33, 41, 44]. In grapevine, NAC60, NAC33, NAC03, and NAC61 form heterodimers that enhance transcriptional activation of shared targets [23, 47]. Here, we expanded the NAC-NAC interaction network by identifying and validating additional heterodimers, refining transcriptional relationships within this family. Heterodimer formation occurs both among NACs with similar expression profiles (e.g., NAC13-NAC33, NAC17-NAC26 and NAC11-NAC61) and between early- and late-expressed NACs (e.g., NAC60-NAC03, NAC26-NAC61 and NAC11-NAC17), indicating dynamic temporal coordination. It is thus plausible that a NAC protein interacting with multiple partners, forms these associations in a spatiotemporally distinct manner and/or for diverse biological functions, and this aspect deserves further investigation. Importantly, interacting NACs do not necessarily belong to the same phylogenetic clade, reinforcing the idea that NAC functional specificity cannot be strictly inferred from sequence-based classification[46].

NAC17, previously proposed as a marker of the onset of ripening [17], displays distinct regulatory features. Gene ontology (GO) enrichment of NAC17 targets suggests involvement in phytohormone signaling and redox homeostasis, consistent with its responsiveness to abscisic acid (ABA) and its role in stress adaptation [52, 53]. Also, although NAC17 shows limited direct transcriptional activation of other NACs, it exhibits strong protein–protein interaction capacity and forms heterodimers with key regulators (i.e. NAC11 and NAC26), and we here highlighted *PYL4 abscisic acid receptor* among specific NAC17-NAC26 candidate targets; these findings suggest that NAC17 may act as a central connector between developmental and environmental signaling pathways.

NAC61 emerges as a central hub within the NAC regulatory network. Previous work demonstrated that NAC60 regulates NAC61 expression and forms heterodimers with it to activate shared targets such as *MYB14*, forming feed-forward loops [47]. Here, we show that *NAC61* is additionally regulated by NAC11, NAC33, and multiple NAC–NAC heterodimers, and that it can activate several NACs both independently and as part of protein complexes. This extensive connectivity reinforces its central role in coordinating ripening progression and stress responses.

NAC05 also plays a prominent role in the NAC-centered network. It is activated by several upstream NACs belonging to the same clade of major ripening regulators and participates in feed-forward loops with NAC01. GO enrichment analysis indicates that NAC05 targets are associated with light response and pathogen defense, suggesting a role in integrating developmental and environmental signals.

In contrast, NAC01 and NAC37 appears to function as peripheral regulators. They show limited overlap in binding sites with other NACs (**Fig. 2f-g**) and NAC37 also possesses a distinct binding motif (**Fig. 2c**), suggesting specialization for specific regulatory processes. We have also highlighted repressive activities relating to NAC01, and, according to DLRAs, similar repressive roles may also apply to NAC11, NAC17 and NAC37 although further validation is required.

To explore the biological processes regulated by NAC TFs, we identified 31 genes commonly bound by 12 NACs. Expression analysis revealed three major regulatory patterns: (i) downregulation of genes expressed during early berry development, (ii) transient activation at veraison of genes likely involved in signaling processes initiating ripening, and (iii) gradual upregulation of genes associated with ripening progression. These patterns suggest that NAC TFs control ripening onset through coordinated repression and activation of distinct gene sets. Among genes peaking at veraison, we identified a UDP-glucose pyrophosphorylase, a key enzyme in UDP-glucose production. While its signaling role in fruit ripening remains poorly understood, UDP-glucose may participate in sugar sensing pathways and interact with hormonal signaling [54, 55]. Supporting this hypothesis, several sucrose-phosphate synthases and sucrose synthases are targeted by NAC TFs, suggesting a role in regulating sugar metabolism during ripening. We also identified a GH3.6-like auxin-amido synthetase among NAC targets, implicating NAC TFs in auxin homeostasis. GH3 enzymes conjugate indole-3-acetic acid (IAA) to amino acids, reducing active auxin levels [56]. Auxin is known to delay ripening, and previous studies have shown that auxin treatment represses NAC expression, while NAC overexpression affects auxin-related genes [57]. Together, these findings suggest that NAC TFs may promote ripening by modulating auxin levels. Chlorophyll degradation is another process directly regulated by NAC TFs [22, 23]. Most NACs activate the expression of *SGR1*, a key enzyme in chlorophyll breakdown, leading to de-greening. This function is conserved across species, as similar regulatory relationships have been reported in tomato [58], peach [59], and kiwifruit [60]. NAC binding sites cluster within the *SGR1* promoter, suggesting cooperative regulation by NAC dimers. NAC18, in particular, appears to play a prominent role in chlorophyll metabolism, potentially through regulation of chlorophyll b reductase genes such as *NYC1* [61].

Our analysis also enabled the prioritization of key NAC regulators. Transcriptomic comparisons between ‘Pinot Noir’ and its early-ripening variant PNP [20] identified *NAC18*, together with *NAC60*, as acting at the onset of ripening. Functional assays in strawberry further demonstrated that both NACs can induce ripening-related processes and partially rescue ripening defects in the *rif* mutant, with NAC18 showing a stronger effect. Although both NACs promoted early achene pigmentation, increased soluble sugar content at harvest was observed in *NAC18*-overexpressing fruit. The absence of a comparable response to *NAC60* overexpression does not preclude its involvement in sugar accumulation in grape berries. Species-specific differences in the availability of interacting partners, the cis-regulatory architecture of target genes or the timing of their expression may influence the activity of grapevine NACs in this heterologous system.

In grapevine, the functional enrichment of NAC18 targets points to an additional layer of regulation during berry ripening. The overrepresentation of genes involved in chromatin organization suggests that NAC18 may participate in the epigenetic regulation of this developmental transition. Similar functions have been reported for its orthologs, including tomato NOR [62] and peach PpNAC1 [63], which regulate DNA methylation dynamics. NAC18 may therefore act as a master regulator integrating transcriptional and epigenetic control of ripening.

Finally, comparative analyses across species support the conservation of NAC-centered regulatory networks in non-climacteric fruit ripening [49]. Orthologs such as FaRIF, NOR, and PpNAC1 share functional roles in regulating ripening-associated genes and interacting within NAC hierarchies [24, 33, 37]. These findings strongly support the central role of NAC TFs as key integrators of developmental, metabolic, and environmental signals controlling fruit ripening.

## Conclusions

In summary, we identified and characterized twelve berry ripening-related NACs that are intimately connected with each other forming an intricate and complex web, providing a finely tuned control system taking place at the onset of berry ripening. The proposed hierarchical NAC-centered regulatory network represents the most complete description of the transcriptional and physical relationships among grapevine NAC TFs and of their dynamics during berry development. Further systematic analyses of NAC protein interactions, as well as negative intra and autoregulatory mechanisms, will be essential to understand how diverse regulatory outputs are generated during ripening and to identify allelic variants associated with ripening traits through genome-wide association studies (GWAS). We also demonstrated that to gain a deeper understanding of the regulation of the NAC network in plant growth and development, combining bioinformatics and systems analyses is crucial, and of great value in predicting the role of NAC proteins in the regulatory network and inferring their functions.

## Methods

### Plant material

*Vitis vinifera* cv. ‘Syrah’ fruiting cuttings grown and propagated as described in Mullins *et al.* [64] were used for collecting grapes and leaves for CDS and genomic regions isolation.

For transient *NAC* overexpression, *Vitis vinifera* cv. ‘Sultana’ plantlets were *in vitro* micro-propagated and cultivated within a growth chamber at 25°C with a 16 h photoperiod.

*Nicotiana benthamiana* plants were grown from seeds in a greenhouse maintained at temperatures between 21°C and 30°C, relative humidity of approximately 32-50% and a 15/9 hours of light/dark cycle. Grapevine protoplasts were isolated from *Vitis vinifera* cv. ‘Chardonnay’ *calli* obtained and propagated as previously described [65]

*Fragaria vesca* cv. ‘Reine des Vallées’ and *Fvrif-6* (CRISPR/Cas9 knockout mutant in the *F. vesca* cv. ‘Ruegen background’) plants were grown in a greenhouse under natural sunlight conditions at IHSM (Málaga, Spain).

### Nucleic acids preparation

For all the grapevine NACs CDS isolation and cloning, the total RNA was isolated from 400mg of ground *Vitis vinifera* cv. ‘Syrah’ berry pericarp using the Spectrum^TM^ Plant Total RNA kit (Sigma-Aldrich). The RNA samples were quantified with the NanoDrop spectrophotometer (NanoDrop Thermo Scientific Technologies) and 1µg of RNA was treated with the TURBO DNA-free™ kit (Ambion). DNase-treated RNA was used for cDNA synthesis using the enzyme Super-Script^TM^ III Reverse Transcriptase (Invitrogen).

For the regulative regions isolation and cloning, the *Vitis vinifera* cv. ‘Syrah’ genomic DNA was extracted from young leaves as previously reported [22].

### Gene cloning and vector engineering

The *NACs* CDSs and all the regulative region sequences were amplified from berry pericarp cDNA and leaf gDNA, respectively, using KAPA HiFi DNA polymerase (KAPA Biosystems, Wilmington, MA, USA) and the primers listed in **Additional File 1: Table S2**. The PCR products were directionally cloned into the *pENTR/D-TOPO* Gateway entry vector (Invitrogen, Thermo Fisher Scientific, Waltham, MA, USA) and then transferred by site specific LR Gateway^R^ recombination into a specific binary vector (Laboratory of Plant Systems Biology, PSB; Ghent University, Belgium) for functional analysis. The *pIX-HALO*, *pK7GW2.0*, *pnYGW* and *pGWcY* vectors were used for the *NAC*s CDS (*NAC01*, *Vitvi01g01722*; *NAC05*, *Vitvi17g00622*; *NAC08*, *Vitvi18g00250*; *NAC11*, *Vitvi14g01985*; *NAC13*, *Vitvi02g00673*; *NAC17*, *Vitvi19g00270*; *NAC18*, *Vitvi19g00271*; *NAC26*, *Vitvi01g01038*; *NAC37*, *Vitvi10g00505*) and the *pPGWL7.0* binary vector was used for all the regulative regions of the targeted NAC genes (*NAC01*; *NAC05*; *NAC08*; *NAC20*, *Vitvi13g00699*; *NAC37*). The *NAC03* (*Vitvi10g00437*), *NAC33* (*Vitvi19g01484*), *NAC60* (*Vitvi08g01843*) and *NAC61* (*Vitvi08g01841*) isolation and cloning were previously performed together with the *NAC33*, *NAC60*, *NAC61* and *SGR1* (*Vitvi02g00429*) promoter region cloning [22, 23, 47].

### DNA affinity purification sequencing and motif analysis

The HALO-NAC and the GST-HALO (used as a negative control) fusion proteins were *in vitro* translated using the TNTR SP6 coupled reticulocyte lysate system (Promega). The DNA affinity purification sequencing (DAP-seq) was performed according to specific and dedicated methodologies now established for fruit crops [66]. The sequencing was performed through a NextSeq500 sequencing system, which gave a total of 11 million 75 bp single reads for each sample. DAP-seq data (500ng leaf libraries) for *NAC03*, *NAC33*, *NAC60,* and *NAC61* were retrieved from D’Incà *et al*. [22, 23] and Foresti *et al*. [47]. Read mapping, filtering and peak calling were performed as previously described [22]. Uniquely mapped reads were used for all subsequent steps. For gene annotation, we used V1 transposed to the 12X.2 assembly. Bioinformatic analysis (i.e., libraries alignment, post-processing, and peak detection) was performed as detailed [66]. Motifs were detected and assigned using RSAT Plants NGS ChIP-Seq peak-motifs analysis and RSAT Plants Motif Discovery dyad-analysis (http://rsat.eead.csic.es/plants/index.php), and the MEME-Chip software (https://meme-suite.org/meme/tools/meme-chip).

### Transient expression in *Nicotiana benthamiana* leaves

Each *NAC*-overexpressing constructs and the corresponding empty vector were transiently expressed in *Nicotiana benthamiana* leaves via *Agrobacterium tumefaciens* strain EHA105. For each test, three fully expanded young leaves were syringe infiltrated as previously described [22], and phenotypic analysis was carried out over three days after agroinfiltration.

### Pigment analysis

Pigments were extracted from 0.28 cm^2^ frozen leaf discs ground in a 1 mL 85% acetone solution buffered with Na_2_CO_3_. The extracts were incubated overnight at 4°C under gentle rotation. Leaf debris was removed by centrifuging at 12.000 xg for 10 minutes at 4°C. Absorption spectra were recorded at room temperature (22°C) using an OLIS SLM DW-2000 Aminco spectrophotometer using a 1 cm path quartz cuvette. Chl / Car ratio, µg of total Chl, Chl *a* and Chl *b* cm^−2^ were calculated by fitting of the acetonic extracts with the spectra of individual pigments [67]. Absorption spectra of intact *Nicotiana benthamiana* leaves were recorded at room temperature (22°C) using an Ocean Insight SR-6NVN500-50 spectrofluorometer.

### Dual-Luciferase Reporter Assay

The *pK7WG2.0* vectors containing the *NACs* CDS and the *pPGWL7.0* vectors harboring the *NACs* regulative regions were transferred to *Agrobacterium tumefaciens* C58C1 strain by electroporation (Bio-Rad electroporation instrument, 25 μF, 200 Ω and 2.5 kV). The Dual-Luciferase Reporter Assay (DLRA) was performed on three fully expanded infiltrated *Nicotiana benthamiana* leaves from three different plants, as previously described [23]. A reference vector overexpressing rLUC was used to normalize fLUC luminescence. The assay was performed on fresh leaf disks collected 72 hours after *Agrobacterium*-mediated infection and following the manufacturer’s instructions (Promega) and luminescence were detected using a Tecan Infinite ® M200 PLEX instrument.

### *NAC* genes ectopic overexpression in grapevine and gene expression analysis

The *35S:NAC01*, *35S:NAC03*, *35S:NAC11*, *35S:NAC13*, *35S:NAC17*, *35S:VviNAC18*, *35S:NAC26*, *35S:NAC37* constructs and the corresponding empty vector were transiently expressed in grapevine via *Agrobacterium tumefaciens* strain C58C1. Five-week-old *in vitro* plantlets of *Vitis vinifera* cv. ‘Sultana’ were vacuum infiltrated with each of the transformed bacteria strains (tests and control) at 0.5 OD_600nm_. Plants were immersed in the bacterial suspension and vacuum infiltrated two times for 2 min at 90kPa. Immediately after the agroinfiltration, the plants were put in glass jars with sterile perlite and rinsed with sterile water for the *in vitro* recovery. Seven days after the infiltration, the apical leaves of the three plantlets of each transfection were collected and ground with liquid nitrogen for RNA extraction. Agro-infected plantlets were screened for the confirmation of the *NACs* transient overexpression and the for candidate target genes expression by RT-qPCR by using primers reported in **Additional File 1: Table S1**. The *NAC33*, *NAC60* and *NAC61* overexpressing plants were previously produced [22, 23, 47]. For gene expression analyses, RNA extraction, and cDNA synthesis, and RT-qPCR analyses were performed as described by Bellon [57] using SYBR green qPCR Master mix (Promega) and a QuantStudio 3 Real-Time PCR System (Thermo Fisher). The RT-qPCRs were set up and performed according to the instrument and enzyme manufacturers instruction with an appropriate annealing temperature for each set of primers. Amplification efficiency was calculated from raw data using the LingRegPCR software and the Mean Normalized Expression (MNE) final values were calculated according to [68]. Each expression value is reported to the relative expression of the grapevine *UBIQUITIN1* (*UBI1*; *Vitvi16g01364*) internal control.

### Grapevine protoplast isolation, transfection and bimolecular fluorescence complementation assay

For the Bimolecular Fluorescence Complementation (BiFC) assay, the *NACs* CDS were cloned into the *pnYGW* and *pGWcY* Gateway vectors according to their candidate mutual interactions. As a positive control, the nuclear homodimerization of AtbZIP63 was tested [23], by using the *pUC-SPYNEGW* and *pUC-SPYCEGW* vectors. *Vitis vinifera* cv. ‘Sultana’ protoplasts were isolated from embryogenic *calli* and transfected according to Bertini et al. [65], cultured into multi-well plates in the dark at 25°C and analyzed 24h after transfection. The YFP signal was detected using the EVIDENT FV4000 Inverted confocal microscope (https://cpt.univr.it/en/imaging-platform/).

### Transient overexpression in *Fragaria* spp

*Fragraria* spp. plants were cultivated in a substrate composed of universal soil and river sand (3:1, v/v). The constructs *35S:VviNAC18*, *35S:VviNAC60*, and the corresponding empty vector were transiently expressed in strawberry fruits at the green developmental stage via *Agrobacterium tumefaciens* strain GV3101, as in Li et al. [37]. *Agrobacterium* cultures were adjusted to an OD₆₀₀ of 0.8 for each construct and co-infiltrated with the silencing suppressor p19 at an OD₆₀₀ of 0.2. Bacterial suspensions were prepared in standard infiltration buffer (10 mM MES, pH 5.6, 10 mM MgCl₂, 1 mM acetosyringone). Fruits were harvested 14 days post-infiltration, immediately frozen in liquid nitrogen, and stored at −80 °C until further analysis. Total RNA was extracted from infiltrated strawberry fruits after removal of achenes, as previously described by Gambino et al. [69]. One microgram of total RNA was treated with DNase I (TURBO™ DNase, Invitrogen) to remove genomic DNA contamination, and first-strand cDNA synthesis was performed using the iScript™ cDNA Synthesis Kit (Bio-Rad), following the manufacturer’s instructions. The resulting cDNA was diluted 25-fold, and 4 µL was used as template for each quantitative PCR reaction. qRT-PCR analyses were performed using SsoFast™ EvaGreen® Supermix (Bio-Rad) and gene-specific primers (**Additional File 1: Table S1**) on a CFX96™ Real-Time PCR Detection System (Bio-Rad). Relative gene expression levels were calculated using the ΔΔCt method, with *FaCHP1* used as the reference gene for normalization. The Mean Normalized Expression (MNE) final values were calculated as described for grapevine expression analysis.

### Quantification of soluble sugars in strawberry fruit

Glucose, fructose and sucrose were quantified in strawberry fruit extracts by high-performance liquid chromatography coupled to evaporative light scattering detection (HPLC–ELSD) using an Agilent 1260 system equipped with a 1260 Infinity III detector (Agilent Technologies, Santa Clara, CA, USA). Following Bullock (https://www.agilent.com/library/applications/SI-01220.pdf), extracts (20 µL) were separated on a Hi-Plex Ca column (300 × 7.7 mm, 8 µm) at 80 °C with ultrapure water as the isocratic mobile phase (1.0 mL min⁻¹, 20 min). The nebulizer and evaporator were set to 50 °C, with nitrogen supplied at 1.2 standard L min⁻¹. Sugars were identified by matching retention times to those of authentic standards (Sigma-Aldrich, St. Louis, MO, USA) and quantified from integrated peak areas using individual external calibration curves (0.01–1 mg mL⁻¹).

### Bioinformatic and statistical approaches

#### Gene co-expression network construction, clustering and visualization

The gene co-expression data, based on the 74 NAC genes, were downloaded from the aggregate gene co-expression network (AggGCN)-App on the Vitis Visualization module of the PlantaeViz platform (https://plantaeviz.; [70]. For each NAC gene pair, the network reports an interaction value, which corresponds to the frequency of SRA Studies where a co-expression relationship passed the top 420 threshold (420 roughly equals 1% of all VCost.v3 gene models). As an additional filtering step, only NAC genes that were reciprocally paired (i.e., source: NAC_A to target:NAC_B, and source:NAC_B to target:NAC_A) were kept. The resulting dataset was analyzed in the R environment (v4.3) using the igraph function (v2.0.3) for network clustering (walktrap algorithm with 4 steps) and the ggnetwork function (v0.5.13) for network visualization. To further explore berry-related relationships, a berry-specific co-expression network (1,615 RNA-Seq runs from 67 Bioprojects) was downloaded from the same platform. For the adjacency visualization (**Fig. 1b**), co-expression links among NAC genes were retrieved from both the aggregate (tissue-independent) and berry-specific networks without applying the reciprocal filter.

#### DAP-seq peak analysis

GEM peak caller outputs for each NAC gene were converted into BED files, and overlapping peaks were merged using the bedtools (v2.29.0) merge command with the −o mean parameter. To identify peaks shared between NAC pairs, an all-versus-all comparison was performed using the bedtools intersect command, and the number of shared peaks was computed both genome-wide and within the proximal regulatory region (–2.5 kb to +800 bp from the transcription start site). Spearman correlation coefficients were calculated on log-transformed peak score values to reduce the impact of skewed distributions and stabilize variance across NAC datasets. Hierarchical clustering (average linkage) was applied to both rows and columns of the correlation matrix to group NACs with similar binding profiles. Heatmaps were generated using the ComplexHeatmap package.

#### Expression profile and hierarchical clustering

The heatmaps and the hierarchical cluster (HCL) analyses were obtained by processing gene-row normalized transcriptomic data in the MeV software (https://sourceforge.net/projects/mev-tm4).

#### Phylogenetic analysis

NAC protein sequences (**Data Set S9**) from different species were aligned using MAFFT with default settings [71]. The maximum likelihood phylogenetic tree (**Data Set S10**) was constructed in IQ-TREE with a bootstrap analysis of 1000 replicates [72].

#### Absorbance analysis

Raw leaf absorbance values (**Fig. 4a**) were normalized to the treatment- and experimental-session-specific mean at 0 h, log-transformed, and analyzed using a linear mixed-effects model. Treatment (NAC or CTRL), sampling time (0, 24, 48, and 72 h; categorical), and their interaction were included as fixed effects together with experimental session; leaf identity was included as a random intercept to account for repeated measurements. Estimated marginal means were calculated at 0, 24, 48, and 72 h. Each NAC treatment was compared with its contemporaneous CTRL at the three post-baseline sampling times (24, 48, and 72 h) using two-sided contrasts. P-values were adjusted using the multivariate-t method across a single family of 36 contrasts (12 NAC treatments × three sampling times).

#### Pigment analysis

Pigment measurements from individual infiltrated leaves at 72 h were analyzed separately for total chlorophyll, chlorophyll a, chlorophyll b, the chlorophyll-to-carotenoid ratio, and the chlorophyll a-to-b ratio (**Fig. 4c; Additional File 1: Fig. S4**). Measurements were log-transformed and analyzed using generalized least-squares models containing experimental session and NAC treatment as fixed effects and allowing treatment-specific residual variances. Each NAC was compared with CTRL using a two-sided test, with Holm’s correction across the 12 NAC comparisons within each endpoint. For visualization, values were adjusted for the experimental session and displayed on a common scale.

#### Promoter specific and pairwise dual-luciferase reporter assays

For both individual-NAC (**Fig. 3d and 5b; Additional File 1: Fig. S8**) and pairwise (**Fig. 5d**) DLRAs, up to three fLUC/rLUC leaf disc measurements per biological replicate were averaged before statistical analysis. Biological replicates were retained when at least one leaf disc measurement was available. Biological-replicate means were log-transformed and analyzed separately for each promoter and assay type using linear models containing experimental session and treatment as fixed effects. Within each promoter and assay type, each NAC treatment or NAC pair was compared with CTRL using two-sided contrasts, with Dunnett’s correction across all treatment-versus-CTRL comparisons. For visualization of individual-NAC assays, biological-replicate means were adjusted for the experimental session effect estimated by the corresponding linear model and expressed relative to the geometric mean of the adjusted CTRL observations. Pairwise assays were visualized as heatmaps of model-estimated geometric pair-to-CTRL ratios (**Fig. 5d**).

#### Interaction factor

To test interactions, the individual-NAC and pair-assay biological means were additionally analyzed together in a promoter-specific model containing experimental session and treatment as fixed effects. Because treatment effects were expressed as fold changes relative to CTRL and analyzed on the logarithmic scale, the reference expectation for the combined response was defined as the product of the individual NAC fold changes. The interaction factor (If) was defined as:

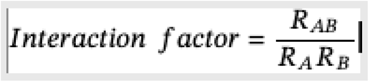

where R_A_, R_B_, and R_AB_ denote the model-estimated responses relative to CTRL for the individual NACs (A and B) and their pair (AB). A value of 1 indicates agreement with the multiplicative expectation, whereas values greater or less than 1 indicate a stronger or weaker response than expected, respectively. The interaction factor was estimated by exponentiating the log-scale contrast AB - A - B + CTRL. Interaction contrasts were tested using two-sided tests, with p-values adjusted by Holm’s correction within each promoter. An interaction factor greater than 1 with a Holm-adjusted P < 0.05 was classified as a positive interaction. A pair was classified as showing synergistic activation only when it showed a positive interaction and its activity was greater than CTRL (Dunnett-adjusted P < 0.05).

## Ethics approval and consent to participate

Not applicable

## Consent for publication

Not applicable

## Availability of data and materials

The datasets supporting the conclusions of this article are included within the article (and its additional files). Grapevine sequence data from this article can be found in the BankIt3046459 data library under accession numbers: PX910570 (*NAC01*, CDS); PX910571 (*NAC05*, CDS); PX910572 (*NAC08*, CDS); PX910573 (*NAC11*, CDS); PX910574 (*NAC13*, CDS); PX910575 (*NAC17*, CDS); PX910576 (*NAC18*; CDS); PX910577 (*NAC26*, CDS); PX910578 (*NAC37*, CDS); PX910579 (*NAC01*, promoter region); PX910580 (*NAC05*, promoter region); PX910581 (*NAC08*, promoter region); PX910582 (*NAC20*, promoter region); PX910583 (*NAC37*, promoter region). DAP-seq raw data have been submitted to GEO, including metadata of samples and conducted analysis (bioinformatic parameters) according to the F.A.I.R. principles (GSE326750: https://www.ncbi.nlm.nih.gov/geo/query/acc.cgi?acc=GSE326750. The biological role of *NAC* genes studied here has been deposited in the Gene Reference Catalogue found at the Grape Genomics Encyclopedia portal (http://grapedia.org/).

## Author contributions

AA performed and supervised experimental trials, interpreted the data, and wrote and edited the manuscript. CFo. performed experimental trials (DAP-seq, DLRA, qPCR, pigment measurements, *Agrobacterium*-mediated infiltration), interpreted the data and wrote the first draft of the manuscript. AS performed DAP-seq bioinformatic analyses. ZG performed and interpreted pigment measurements. MC performed and interpreted clusterization and co-expression analyses, and conducted statistical analyses. OB, CFa, and ED contributed in collecting the data (DAP-seq, DLRA, BiFC and *Agrobacterium*-mediated infiltration). CMP, MFP, and DP performed and interpreted Strawberry’s complementation analyses. CZ contributed in data visualization. LD designed and supervised pigment measurements. NV designed and supervised bioinformatic analyses and networks construction. JTM supervised and coordinated the entire research, interpreted the data, and wrote and edited the manuscript. SZ designed, supervised, and coordinated the entire research, interpreted the data, and wrote and edited the manuscript. All authors read and approved the final manuscript.

## Acknowledgments

The authors would like to thank the Genomics and Transcriptomics and the Imaging platforms of Centro Piattaforme Tecnologiche (CPT) at the University of Verona (https://cpt.univr.it/en/technological-platform-list/). Bioinformatic analyses were performed on the HPC cluster Garnatxa at Institute for Integrative Systems Biology (I2SysBio).

