## additional information for "A hierarchical intra-family transcriptional network of NAC transcription factors behind grape berry ripening": Additional File 1(2).docx

**Additional File 1. Figure S1-S9**

**Figure S1. Berry-specific pattern of expression of the 13 berry ripening-associated *NAC* genes.** The data were retrieved from transcriptomic datasets of cultivars Pinot noir (PN, **a** to **c**) and Cabernet Sauvignon (CS, **d** to **e**) grape berries collected in the 2012, 2013 and 2014 growing seasons (Fasoli et al., 2018). The heatmaps and the HCL analyses were obtained by processing the gene-row normalized data by using the MeV software (https://sourceforge.net/projects/mev-tm4). DFV, days from veraison.

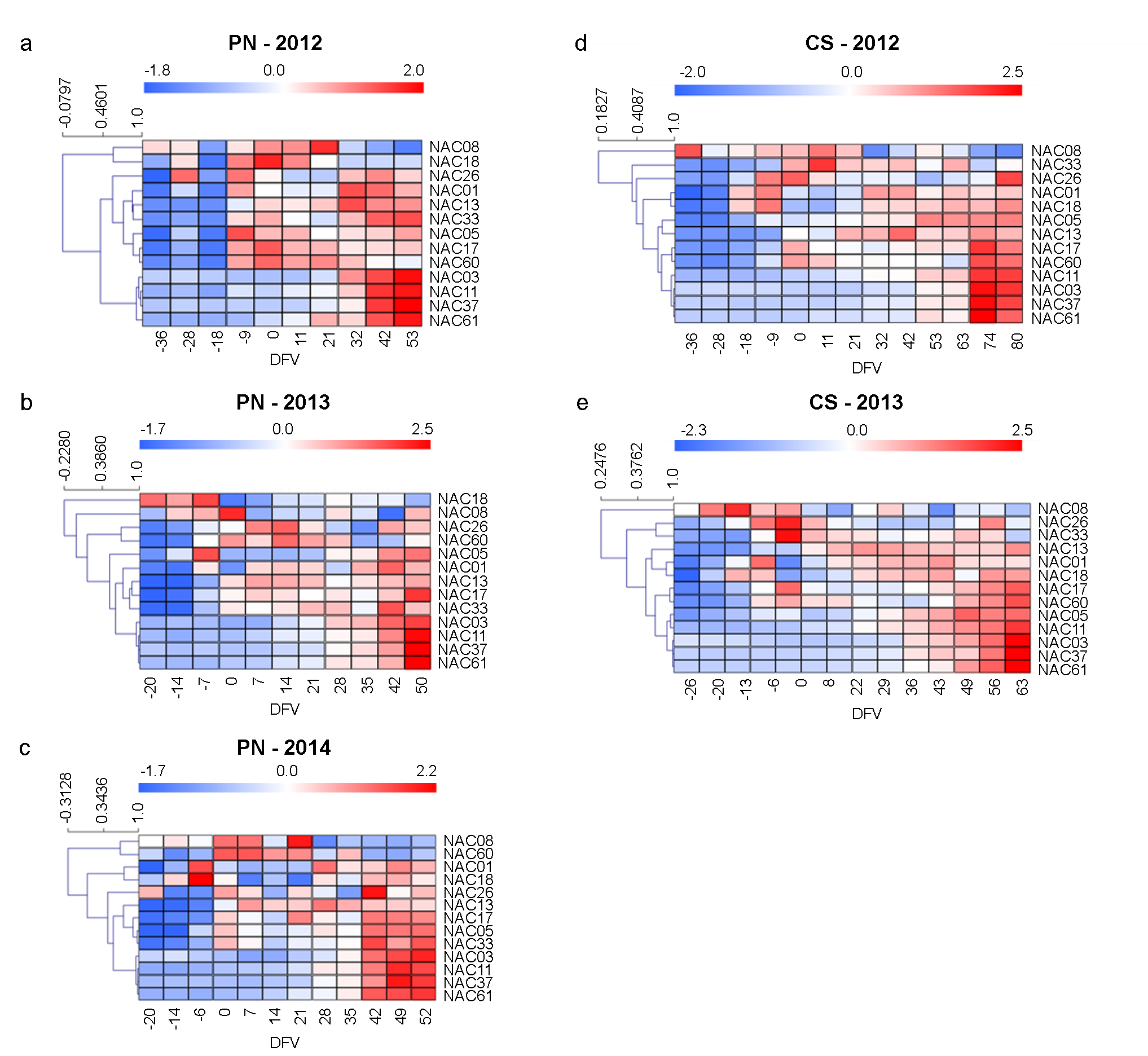

**Figures S2. Detailed DAP-seq analysis.** Genomic distribution of DNA-binding events with respect to their position from the TSS of their assigned genes. The distribution of peak positions is represented in the pie charts (**Data Set S3**). In the upstream region section of the pie charts, the portion of peaks identified between the –2.5kb and the +800bp from the transcription start site (TSS) is highlighted. No peaks were obtained for NAC08.

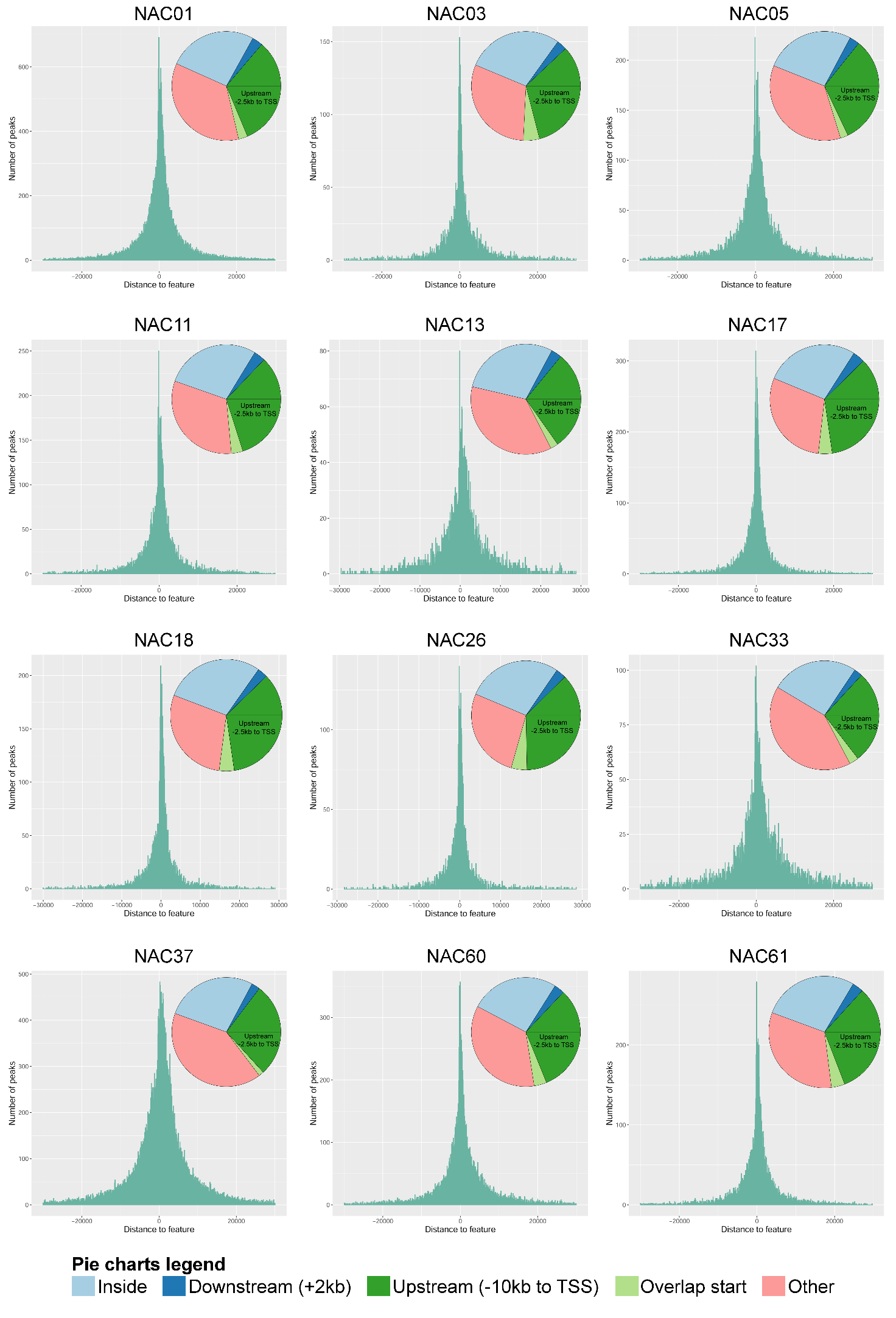

**Figure S3**. **Functional enrichment analysis of genes associated with all the peaks identified by the DAP-seq analysis.**

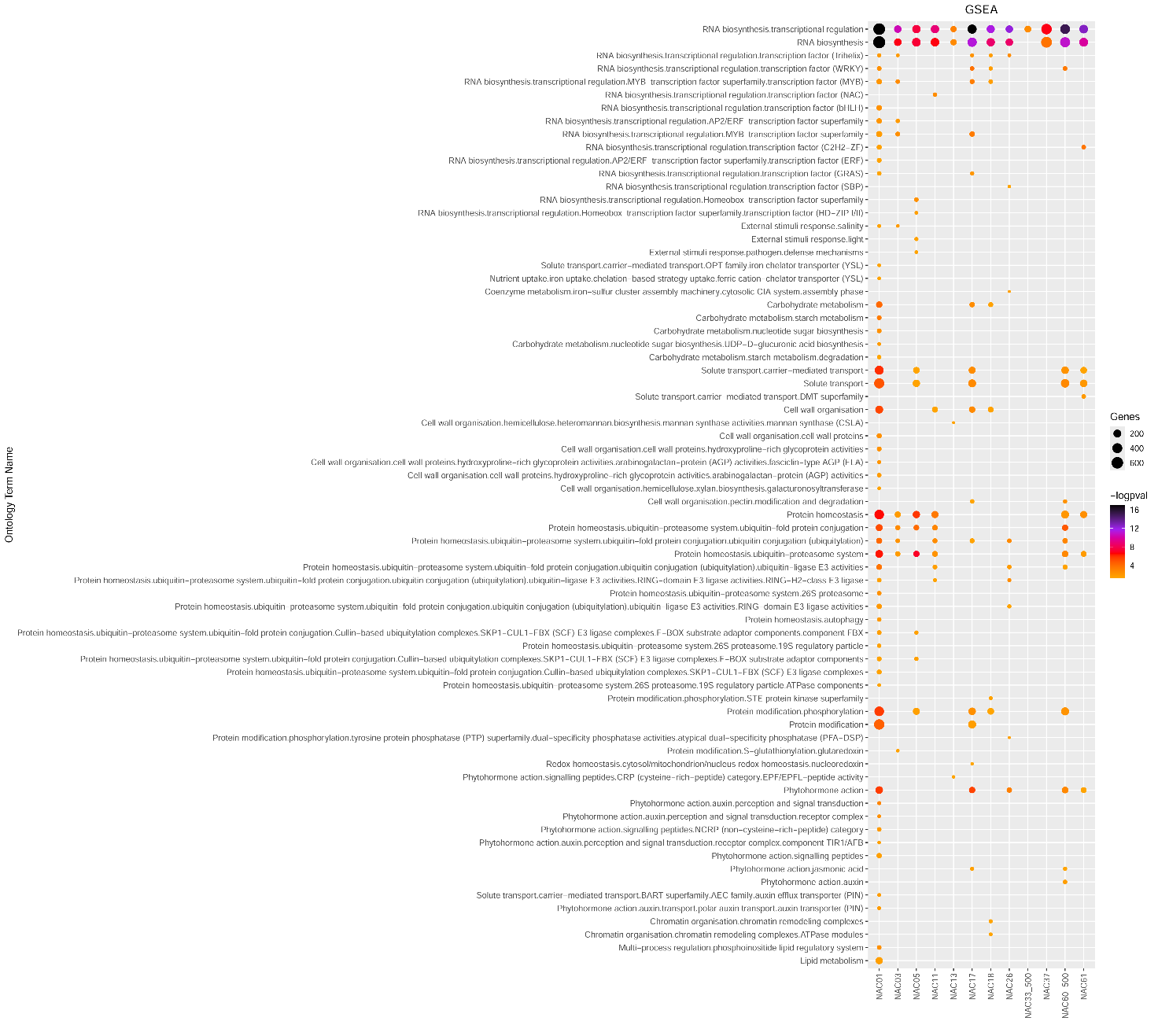

**Figure S4. Pigment composition of *N. benthamiana* leaves. Leaves infiltrated with either the control construct (CTRL) or constructs driving ectopic expression of NAC genes.** Pigments were extracted with 85% buffered acetone from infiltrated leaves (72 h after infiltration). Pigment composition was calculated by fitting the acetonic extracts with the spectra of individual pigments. Values were adjusted for the experimental session and are shown on a common scale. Gray points represent individual biological replicates, open circles represent adjusted mean values, and vertical lines show 95% confidence intervals. Each NAC was compared with CTRL using a two-sided test, and P-values were adjusted by Holm’s method across the 12 NAC comparisons within each endpoint. Red asterisks indicate P < 0.05, P < 0.01, and P < 0.001; adjusted P-values are reported numerically when 0.05 <= P < 0.10.

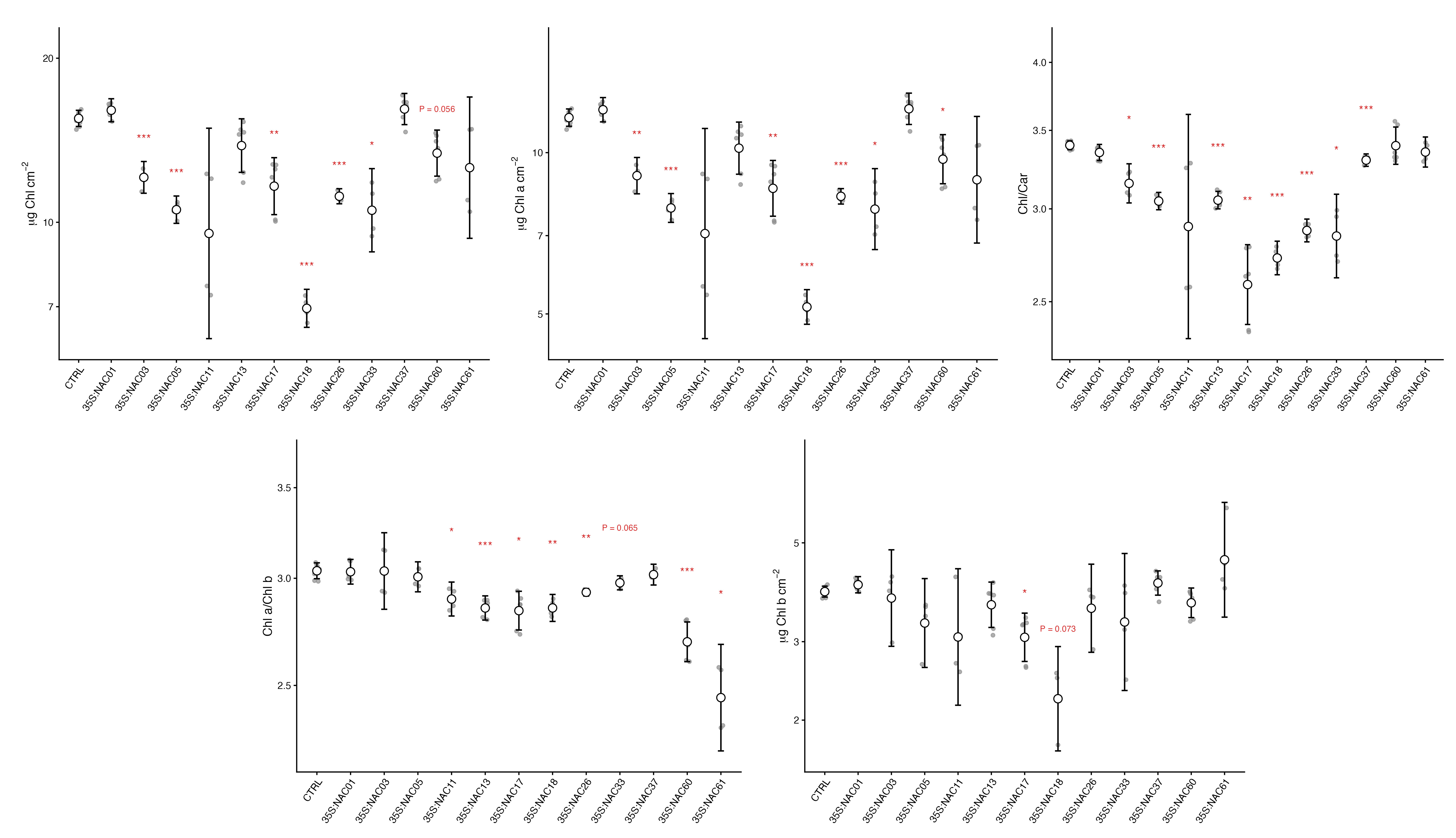

**Figure S5. NAC gene targeted by the ripening-associated NAC. a** NAC family members whose proximal regulatory regions were bound by at least one of the twelve berry ripening-associated NACs. Asterisks highlight NAC genes most targeted and selected for further DLRA analysis. **b** Expression pattern of the highly targeted (bound by more than five NACs) *NAC* genes in grape fruit collected from fruit set to maturity in the 2014 growing season. The data were retrieved from a transcriptomic dataset of cv. ‘Cabernet Sauvignon’ (Fasoli et al., 2018). The heatmap and the HCL analysis were obtained by processing the gene-row normalized data by using the MeV software (https://sourceforge.net/projects/mev-tm4). DFV, days from veraison.

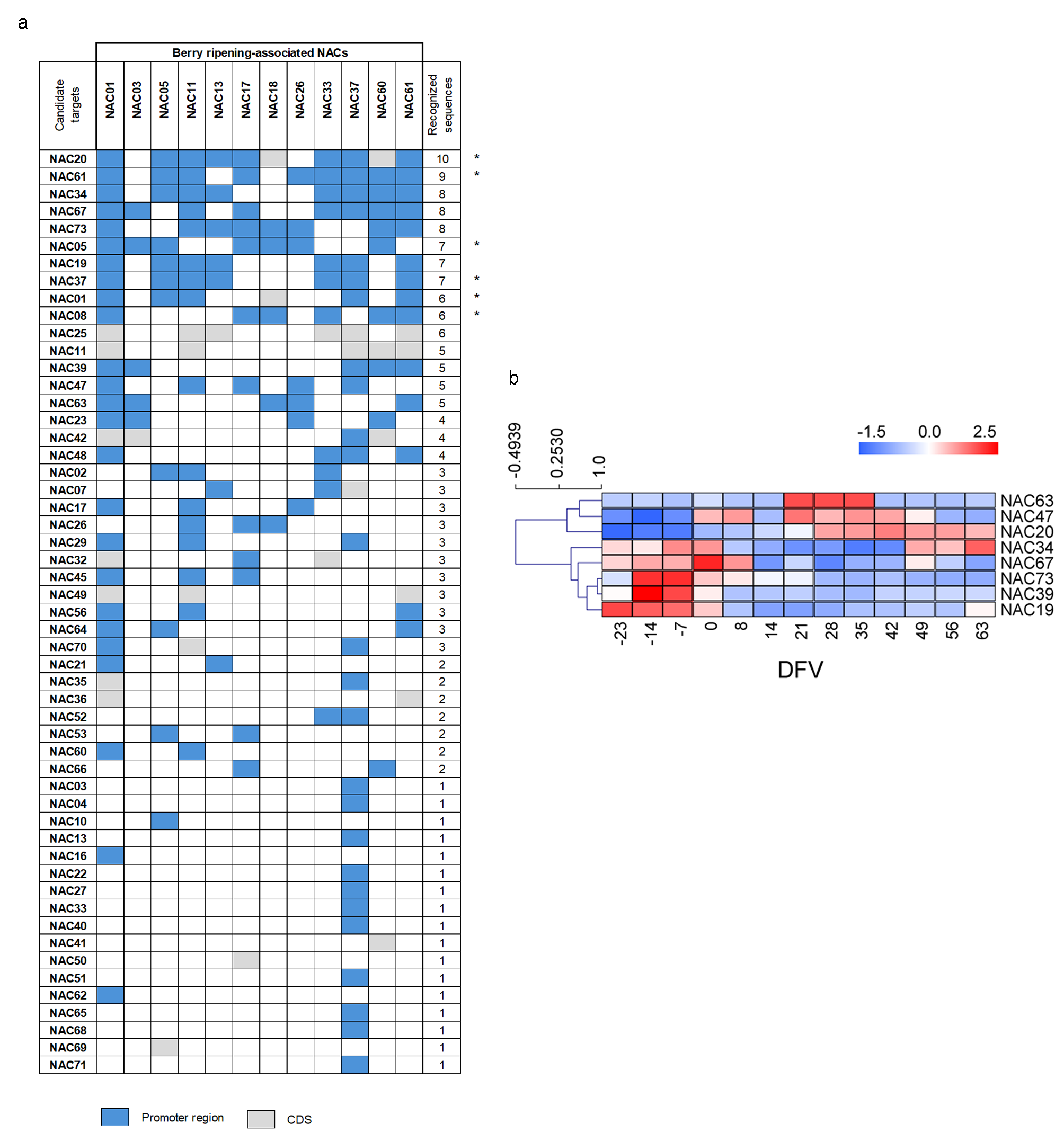

**Figure S6. *NAC* genes transactivation analyses. a** Ripening-associated NACs transient overexpression in grapevine cv. ‘Sultana’ leaves in comparison to the control, were validated by RT-qPCR. Each value corresponds to the mean ± SD of three technical replicates relative to *VviUBIQUITIN1.* Arrows indicate the highest-expressing line and a control line selected to test whether individual NACs could induce the expression of their candidate target *NAC* genes. Transgenic grapevine plantlets overexpressing *NAC33*, *NAC60* and *NAC61* had been previously generated (D’Incà et al., 2021 and 2023, Foresti et al 2024). **b** *NAC61* and *NAC33* promoter activation by NAC01 and NAC11, and by NAC37, respectively. The tests were performed by DLRA in infiltrated *N. benthamiana* leaves. fLUC values are reported relative to the rLUC values and normalized on the negative control that is set to 1 (dotted lines). SE, standard error.

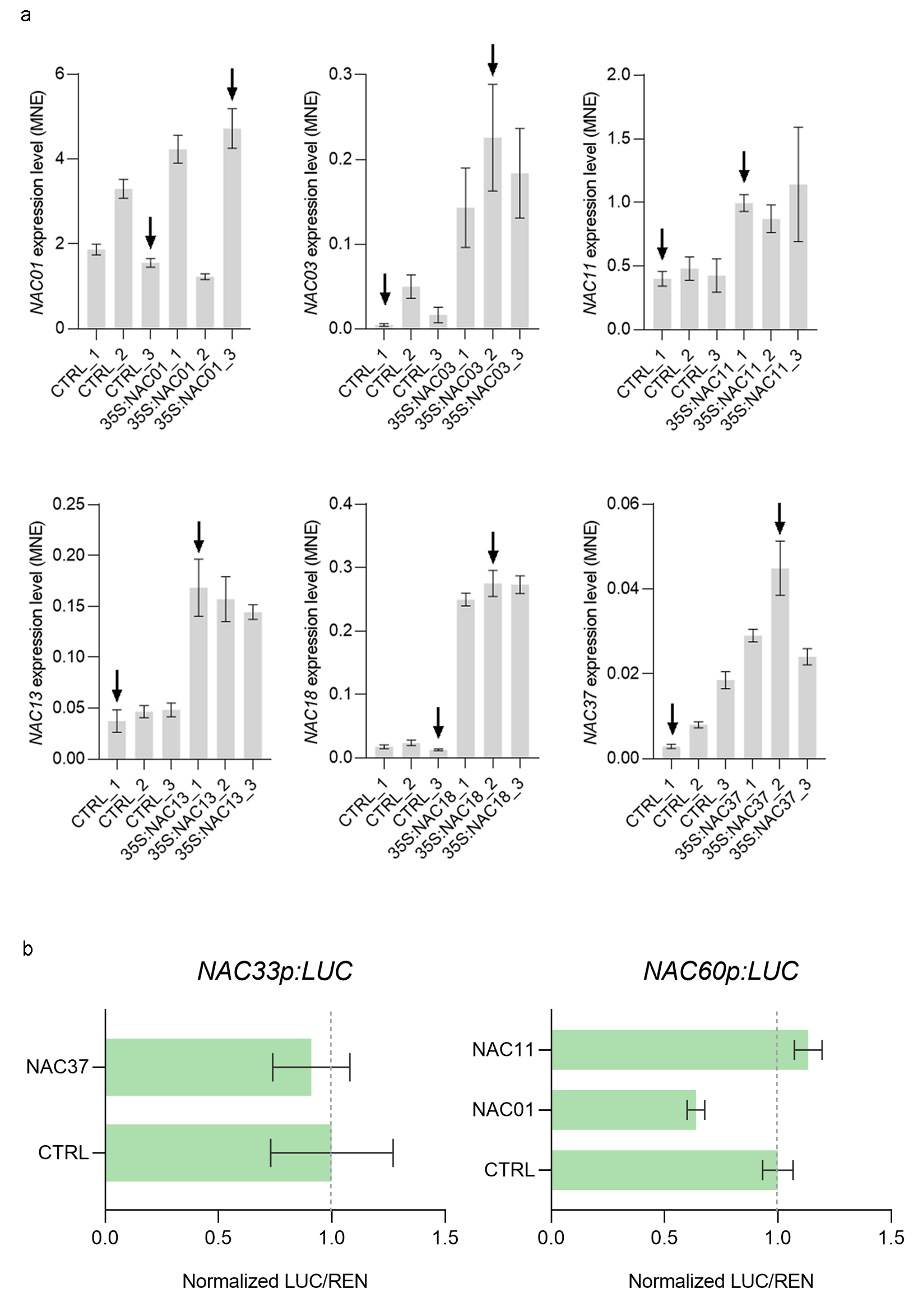

**Figure S7. Reanalysis of publicly available time-series transcriptomic data from cv. ‘Pinot Noir’ (PN) and the early-ripening cv. ‘Pinot Noir Precoce’ (PNP) for the berry ripening associated NACs.** Based on expression dynamics and differential behavior between PN and PNP, *NAC* genes could be grouped into distinct temporal classes. **a)** *NAC* genes displaying a consistent delay in PN relative to PNP. **b)** *NAC* characterized by lower overall expression and in some cases little or no difference between PN and PNP at veraison, with differential expression emerging only at later ripening stages. **c)** Expression pattern of *NAC01,* the only berry NAC with the opposite tendency between PN and PNP (lower in the early ripening variant). The levels of expression are reported as Transcripts Per Million (TPM).

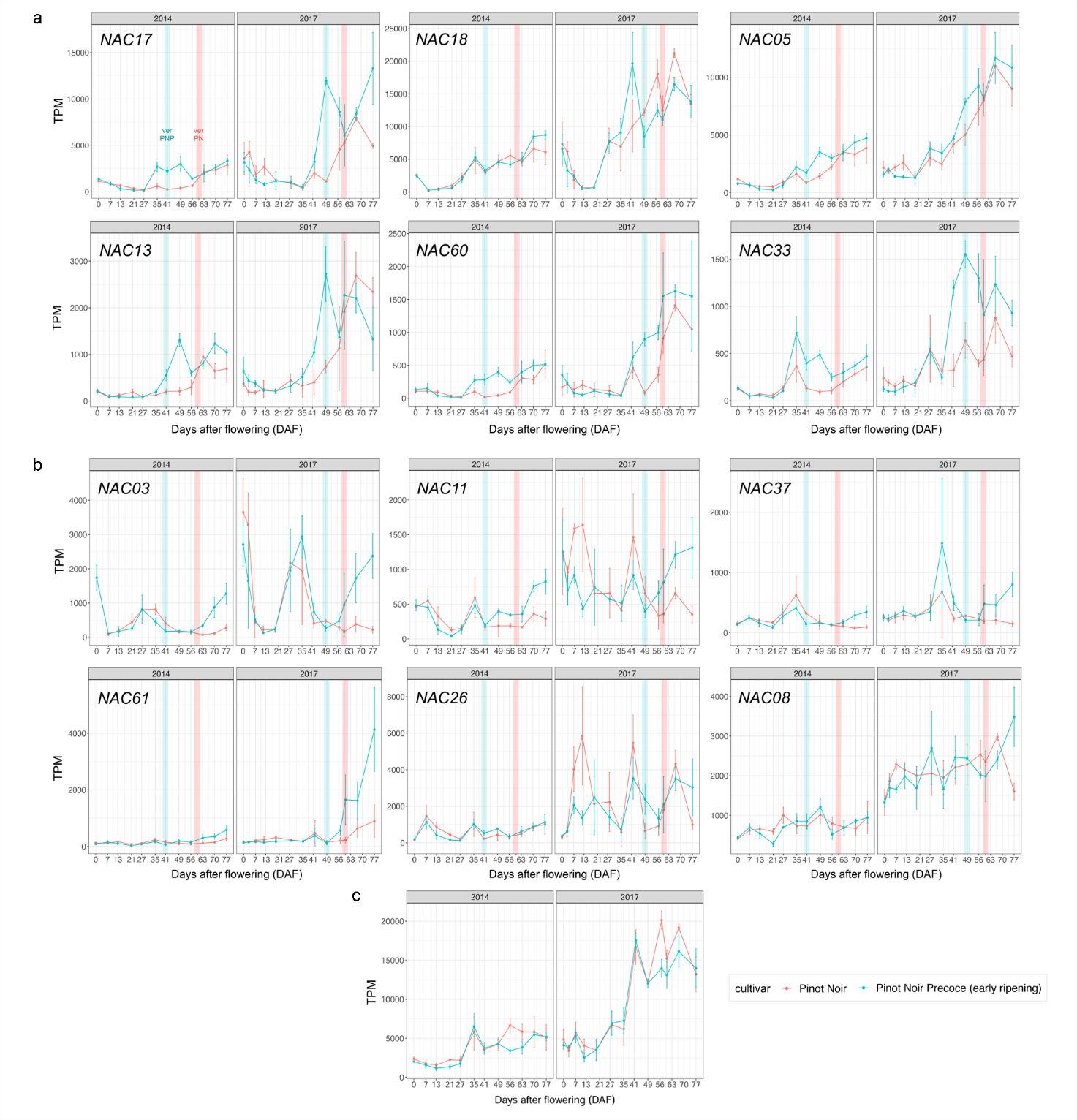

**Figure S8.** **NAC01 reduces NAC-dependent promoter activation in dual-luciferase reporter assays.** SGR1pro **(a)**, NAC20pro **(b)**, and NAC61pro **(c)** promoter activation tested by DLRAs. Individual biological replicates, each represented by the mean of three leaf-disc measurements, are shown as green symbols after adjustment for experimental session and expression relative to the geometric mean of the adjusted CTRL observations. White diamonds indicate model-estimated geometric fold changes in fLUC/rLUC relative to CTRL, and horizontal lines indicate simultaneous 95% confidence intervals. Log-transformed fLUC/rLUC values were analyzed using a linear model containing treatment and experimental session as fixed effects. Red asterisks indicate two-sided Dunnett-adjusted comparisons with CTRL: *P < 0.05, **P < 0.01, and ***P < 0.001. Brackets connect each individual NAC with its NAC01-containing pair and show P values from two-sided contrasts adjusted using Holm’s method across the prespecified pair-versus-partner comparisons. The x-axis is displayed on a logarithmic scale.

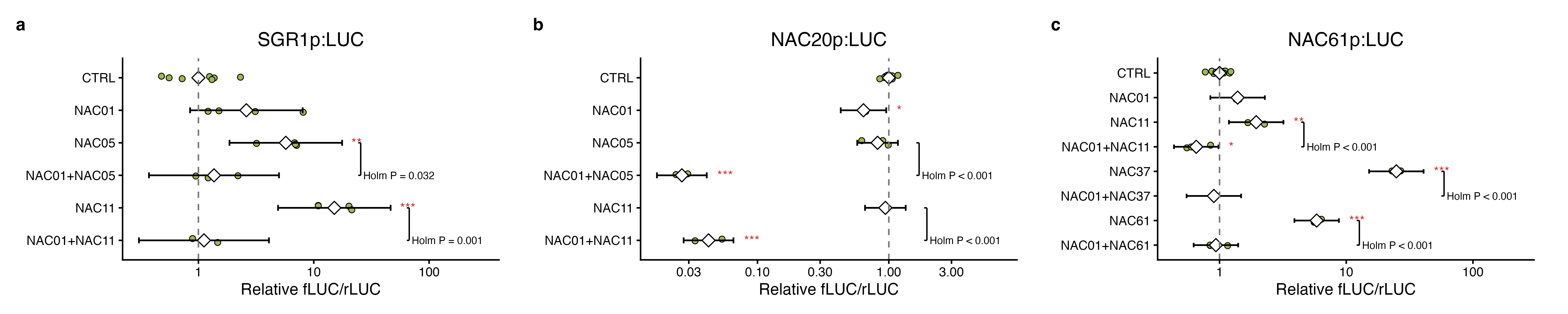

**Figure S9. Reanalysis of publicly available time-series transcriptomic data from cv. ‘Pinot Noir’ (PN) and the early-ripening cv. ‘Pinot Noir Precoce’ (PNP), for highlighted NAC60 and NAC18 candidate target genes.** **a)** *MYAB1* and *TMT1* genes, high confidence target of NAC60 (Zenoni and Matus, 2026), display a consistent delay in PN relative to PNP. **b)** *RAD54* and *DRD1* genes, NAC18 candidate target genes likely involved in chromatin organization, display a consistent delay in PN relative to PNP. The levels of expression are reported as Transcripts Per Million (TPM).

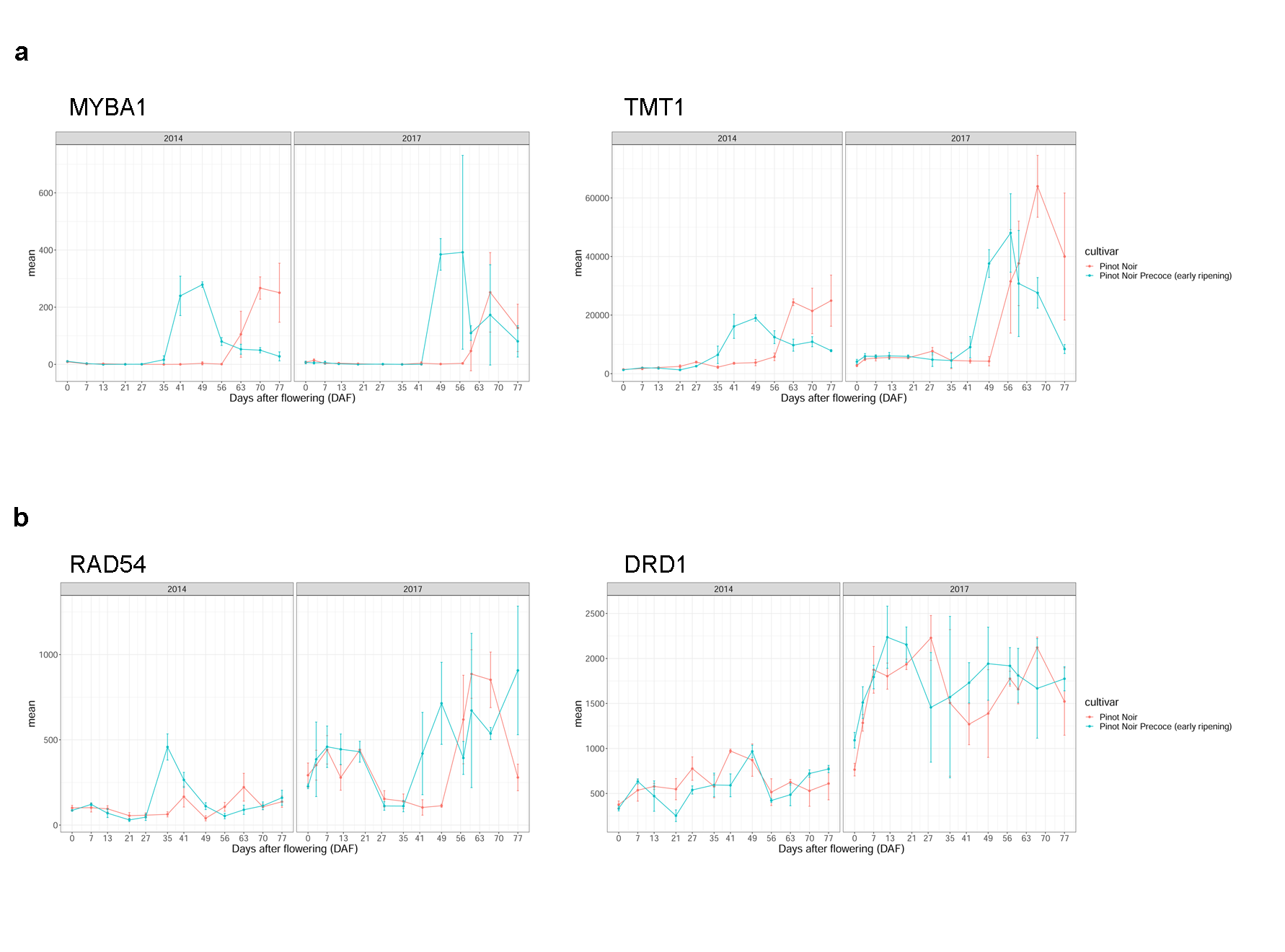

**Table S1. Primer set used**

| ***Vitis Vinifera*** | | | | |
| --- | --- | --- | --- | --- |
| **Target Gene** | | **Function** | **Sequences (5'-> 3')** | |
| **Gene ID (V1 12X UNIQUE ID, COST V3 ID)** | **Gene name** |  |  |  |
| VIT_01s0146g00280; Vitvi01g01722 | VviNAC01 | CDS cloning | Fw | CACCATGGAGAAGCTCAATTTTGTGAAG |
|  |  |  | Rev | TTATGGTTTTCTTCTGAAAGGC |
|  |  | Regolatory region cloning | Fw | CACCCTGTTGAGTGGGAACAGCAA |
|  |  |  | Rev | CGCTAAAAAAATCCTATCAACTCT |
|  |  | RT-qPCR | Fw | TTGCCAGGTGATTTGGAGCA |
|  |  |  | Rev | TCCAGTAACCCGAAACCGTG |
| VIT_17s0000g06400; Vitvi17g00622 | VviNAC05 | CDS cloning | Fw | CACCATGGAAAACATTGCTGGACT |
|  |  |  | Rev | TCAGTAGTTCCAAAGGGGAT |
|  |  | Regolatory region cloning | Fw | CACCTTGCTTTTGCTATCCGTCCT |
|  |  |  | Rev | TCTTTGAAAGTCCGCTAAAATCT |
|  |  | RT-qPCR | Fw | AAAAGCAAGCAGAAACAGAGCA |
|  |  |  | Rev | ATCTATACACTGGCTCACACCT |
| VIT_18s0001g02300; Vitvi18g00250 | VviNAC08 | CDS cloning | Fw | CACCATGACAGCGGAGTTGCA |
|  |  |  | Rev | TCAGAAGGGCTTCTGCA |
|  |  | Regolatory region cloning | Fw | CACCTCCCAACCATAGCTTACCTGTC |
|  |  |  | Rev | ATTAGCTTCTCTCTCCTTCCTCTC |
|  |  | RT-qPCR | Fw | AGCGGAGTTGCAGTTACCTC |
|  |  |  | Rev | TTGCGATGCACATTTACGGC |
| VIT_14s0108g01070; Vitvi14g01985 | VviNAC11 | CDS cloning | Fw | CACCATGAAAGGAAAAAGCAACCCT |
|  |  |  | Rev | TCAGTAATTCCAGAGGCAAT |
|  |  | RT-qPCR | Fw | CTGTCAATTCCCAGACTCCT |
|  |  |  | Rev | CCTGTGAGAACTCTGTTTTC |
| VIT_02s0012g01040; Vitvi02g00673 | VviNAC13 | CDS cloning | Fw | CACCATGGGAGGCGCGTCTCTG |
|  |  |  | Rev | TTACATTACAATCACCAAGTTGTCT |
|  |  | RT-qPCR | Fw | GGTTTTCTACCGAGGACGGG |
|  |  |  | Rev | GACACAAAGCAAAAGCCCCC |
| VIT_19s0014g03290; Vitvi19g00270 | VviNAC17 | CDS cloning | Fw | CACCATGGGTGTACCGGAGAC |
|  |  |  | Rev | TTACTGCCTATATCCAAATCCAC |
|  |  | RT-qPCR | Fw | AGAAGTCCAGAGCGGACTCA |
|  |  |  | Rev | CGAACGGGTCGAGTGAGTTA |
| VIT_19s0014g03300; Vitvi19g00271 | VviNAC18 | CDS cloning | Fw | CACCATGGAGAGCACCGATTCATC |
|  |  |  | Rev | CTAAGCATACCAATTCATGCC |
|  |  | RT-qPCR | Fw | TTCCACGACAAAGAGGTTCC |
|  |  |  | Rev | TGGTGCAATGAAGGAGTCTG |
| VIT_13s0019g05240; Vitvi13g00699 | VviNAC20 | Regolatory region cloning | Fw | CACCATTGGAGAAATGCGCCAGC |
|  |  |  | Rev | AACAGACGGATCTTCAAGAATTG |
|  |  | RT-qPCR | Fw | TGAGATCCCTACATCCTGTGGA |
|  |  |  | Rev | ACAATGCCCTCTAAAATTCCCA |
| VIT_01s0026g02710; Vitvi01g01038 | VviNAC26 | CDS cloning | Fw | CACCATGGATGGAAAAGGCAGCT |
|  |  |  | Rev | TCACTGAAATTCATACACTGGG |
|  |  | RT-qPCR | Fw | CGCGTGACCGTAAGTATCCC |
|  |  |  | Rev | CCCCACATACTTAGCCCCAC |
| VIT_10s0003g00350; Vitvi10g00505 | VviNAC37 | CDS cloning | Fw | CACCATGACATGGTGTAATGACTCAGA |
|  |  |  | Rev | CTATATATCAGCTCTTCCATCTCTATT |
|  |  | Regolatory region cloning | Fw | CACCCTTATTCCGCACCTCGGTCA |
|  |  |  | Rev | CCCTGTTGTTGAGCCTCTATG |
|  |  | RT-qPCR | Fw | TGCGCATGATGGTCCGATAA |
|  |  |  | Rev | ATCAGCTGAGGTGGGCTTTC |
| VIT_08s0007g07670; Vitvi08g01843 | VviNAC60 | RT-qPCR | Fw | CTTCCACACTCGGTCATCTC |
|  |  |  | Rev | GGATGTCGTTGGATTGGCCC |
| VIT_08s0007g07640; Vitvi08g01841 | VviNAC61 | RT-qPCR | Fw | TGTTTGTGCGTATTTGGTTTGGA |
|  |  |  | Rev | TCCATGGTTACACCACTACTGT |
| VIT_16s0098g01190; Vitvi16g01364 - reference gene | VviUBI1 | RT-qPCR | Fw | TCTGAGGCTTCGTGGTGGTA |
|  |  |  | Rev | AGGCGTGCATAACATTTGCG |
| ***Fragaria vesca*** | | | | |
| **Target Gene** | | **Function** | **Sequences (5'-> 3')** | |
| **Gene ID** | **Gene name** |  |  |  |
| FvH4_3g05440 | FvNCED5 | RT-qPCR | Fw | ACGACGAGAAGACGTGGAAG |
|  |  |  | Rev | TGGAGTCTATGAACGTGCCG |
| FvH4_5g01230 | *FvSGR* | RT-qPCR | Fw | AGTGGAGGTCATTTCCTTCTGG |
|  |  |  | Rev | GACCAGAGCCTCCTCCAGTT |
| FvH4_7g15060 - Reference gene | FvCHP1 | RT-qPCR | Fw | TTGGCAGCGGGACTTTACC |
|  |  |  | Rev | CGGTTGTGTGACGCTGTCAT |

**Additional File 1. Figure S1-S9**

**Additional File 2. Phylogenetic tree of NAC proteins of Grapevine (purple), Tomato (yellow), Strawberry (red) and other species (black).** A high-resolution image has been uploaded as a separate PDF file.

**Data Set S1. NAC Aggregate Gene-Co-expression Network (GCN).** Aggregated GCN with the 74 NAC genes (Wang et al., 2013) using all the RNA-seq datasets available in the Sequence Read Archive (SRA) for a Tissue-Independent (TI) approach (<https://plantaeviz.tomsbiolab.com/plantaeviz2/vitviz>).

**Data Set S2. NACs individual GCN in berry-specific datasets.** In each sheet, the targeted genes with the number of interactions are reported for a single NAC source investigated (<https://plantaeviz.tomsbiolab.com/plantaeviz2/vitviz>).

**Data Set S3. All DAP-seq peaks.** In each sheet, all the DAP-seq bound genes are reported for a specific single berry ripening-related NAC. NAC03, NAC33, NAC60 and NAC61 data for the 500ng libraries were obtained from previous works (D'Incà et al., 2021 and 2023; Foresti et al., 2024).

**Data Set S4. All DAP-seq peaks intersection.**

**Data Set S5. Gene Set Enrichment Analysis (GSEA).** GO enrichment analysis on putative target genes identified within proximal regulatory regions

**Data Set S6. Genes targeted within proximal regulatory regions by at least one of the selected NACs.** The 31 genes commonly recognized by all the twelve NACs are highlighted in the second sheet.

**Data Set S7. All the DLRA results.** Summary of the trans-activation of the promoter regions of NAC61, NAC20, NAC05, NAC37, NAC08, and NAC01 using all pairwise combinations of NACs predicted to bind them.

**Data Set S8. BiFC test selection and results.** Based on synergistic transcriptional activation, and on the proximity of binding sites within common target promoter, candidate NAC pairs were tested for physical interaction.

**Data Set S9. Protein sequences of the NAC transcription factors used for phylogenetic reconstruction.** Protein sequences correspond to NAC family members from grapevine (*Vitis vinifera*), tomato (*Solanum lycopersicum*), strawberry (*Fragaria vesca*), and other reference species. These sequences served as the input for the multiple sequence alignment (MSA) performed with MAFFT.

**Data Set S10. Maximum likelihood (ML) phylogenetic tree of the NAC family in Newick format.** This file provides the machine-readable hierarchical structure of the evolutionary relationships among the NAC proteins analyzed in this study, corresponding to the results shown in Fig. 2e and Additional File 2. The tree was constructed using IQ-TREE, with branch support calculated from 1,000 bootstrap replicates.
