## Supplementary figures and images for "A hierarchical intra-family transcriptional network of NAC transcription factors behind grape berry ripening"

### Additional File 2.pdf

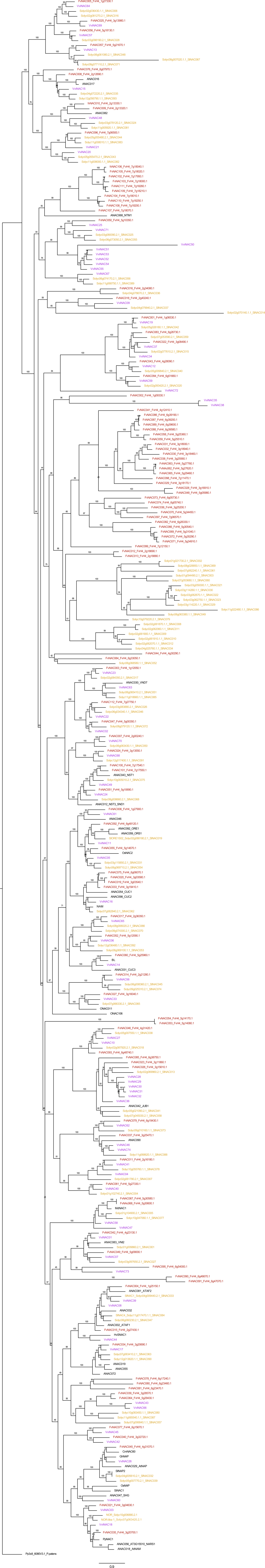

FvNAC005_FvH4_1g27330.1
VviNAC64
Solyc02g036430.1.1_SlNAC006
Solyc02g081270.2.1_SlNAC016
FvNAC025_FvH4_3g13980.1
VviNAC69
FvNAC056_FvH4_5g18130.1
VviNAC57
Solyc03g098190.2.1_SlNAC028
FvNAC057_FvH4_5g21670.1
VviNAC13
Solyc06g061080.2.1_SlNAC048
Solyc08g007020.1.1_SlNAC067
Solyc08g077110.2.1_SlNAC071
FvNAC076_FvH4_6g07970.1
FvNAC008_FvH4_2g12690.1
ANAC016
ANAC017
VviNAC15
Solyc04g072220.2.1_SlNAC035
Solyc12g056790.1.1_SlNAC093
fvNAC010_FvH4_2g13330.1
FvNAC009_FvH4_2g13320.1
ANAC082
VviNAC48
Solyc03g078120.2.1_SlNAC024
Solyc11g005920.1.1_SlNAC081
FvNAC096_FvH4_7g06500.1
Solyc05g055480.2.1_SlNAC044
Solyc11g008010.1.1_SlNAC083
VviNAC21
VviNAC20
Solyc05g055470.2.1_SlNAC043
Solyc11g008000.1.1_SlNAC082
99 100 100 76 100 100 100 100 100 100 100 97 82 100 100 100 100 90 98 100 76 100 100 100 100 100 100 99 100 100 100 100 100
fvNAC106_FvH4_7g18040.1
FvNAC105_FvH4_7g18020.1
FvNAC102_FvH4_7g17950.1
FvNAC103_FvH4_7g18000.1
FvNAC111_FvH4_7g18260.1
FvNAC109_FvH4_7g18210.1
FvNAC104_FvH4_7g18010.1
FvNAC110_FvH4_7g18250.1
FvNAC108_FvH4_7g18200.1
FvNAC107_FvH4_7g18070.1
ANAC068_NTM1
FvNAC050_FvH4_5g10350.1
VviNAC25
VviNAC71
Solyc03g080090.2.1_SlNAC025
Solyc06g073050.2.1_SlNAC055
VviNAC50
VviNAC51
VviNAC53
VviNAC52
VviNAC54
VviNAC55
VviNAC67
Solyc06g074170.2.1_SlNAC056
Solyc11g068750.1.1_SlNAC089
FvNAC016_FvH4_2g34080.1
Solyc04g078670.2.1_SlNAC036
FvNAC018_FvH4_2g40240.1
VviNAC09
Solyc04g079940.2.1_SlNAC037
Solyc02g070140.1.1_SlNAC014
100 100 75 100 100 100 99 100 100 55 100 99 64 100 100 99 94 99 94 76 95 92 100 100 100 58 100 100 65
FvNAC001_FvH4_1g06530.1
VviNAC19
Solyc05g026180.1.1_SlNAC042
FvNAC083_FvH4_6g26730.1
Solyc07g053590.2.1_SlNAC059
FvNAC022_FvH4_3g08490.1
VviNAC37
Solyc02g077610.2.1_SlNAC015
VviNAC34
FvNAC043_FvH4_4g28090.1
VviNAC12
Solyc05g009840.2.1_SlNAC040
FvNAC094_FvH4_6g51660.1
VviNAC59
Solyc02g093420.2.1_SlNAC020
VviNAC72
97 100 51 100 51 100 100 100 100 100 100 100 84 100 100
FvNAC002_FvH4_1g09330.1
VviNAC35
VviNAC38
FvNAC041_FvH4_4g12410.1
FvNAC086_FvH4_6g39190.1
FvNAC087_FvH4_6g39200.1
FvNAC089_FvH4_6g39600.1
FvNAC088_FvH4_6g39580.1
FvNAC058_FvH4_5g25360.1
FvNAC059_FvH4_5g25510.1
FvNAC031_FvH4_3g18930.1
FvNAC032_FvH4_3g18940.1
FvNAC030_FvH4_3g18460.1
FvNAC038_FvH4_3g25560.1
FvNAC063_FvH4_5g27760.1
FvNAc062_FvH4_5g27620.1
FvNAC065_FvH4_5g29460.1
FvNAC098_FvH4_7g11470.1
FvNAC029_FvH4_3g18170.1
FvNAC028_FvH4_3g16910.1
FvNAC048_FvH4_5g05980.1
FvNAC073_FvH4_6g05730.1
FvNAC074_FvH4_6g05740.1
FvNAC036_FvH4_3g25200.1
FvNAC070_FvH4_5g34450.1
FvNAC097_FvH4_7g06570.1
FvNAC082_FvH4_6g26330.1
FvNAC066_FvH4_5g30540.1
FvNAC069_FvH4_5g31040.1
FvNAC072_FvH4_5g35290.1
FvNAC071_FvH4_5g34910.1
FvNAC099_FvH4_7g12150.1
86 100 100 100 100 100 100 99 100 70 80 68 100 100 100 44 100 98 88 43 86 100 100 100 100 64 66 100 87 100 100 100 100 88
FvNAC012_FvH4_2g18690.1
FvNAC013_FvH4_2g18880.1
Solyc01g021730.2.1_SlNAC002
Solyc08g028850.1.1_SlNAC069
Solyc07g062240.1.1_SlNAC061
Solyc01g094490.2.1_SlNAC003
Solyc07g053680.1.1_SlNAC060
Solyc03g059300.1.1_SlNAC021
Solyc03g114260.1.1_SlNAC030
Solyc03g062670.1.1_SlNAC022
Solyc03g062750.1.1_SlNAC023
Solyc03g114220.1.1_SlNAC029
Solyc11g022480.1.1_SlNAC086
Solyc06g063380.1.1_SlNAC049
Solyc10g079220.2.1_SlNAC079
Solyc02g061870.1.1_SlNAC008
Solyc02g062060.1.1_SlNAC011
Solyc02g061900.1.1_SlNAC009
Solyc02g061910.1.1_SlNAC010
Solyc02g062070.1.1_SlNAC012
Solyc04g025760.1.1_SlNAC034
FvNAC044_FvH4_4g30290.1
FvNAC084_FvH4_6g33050.1
Solyc06g068580.1.1_SlNAC052
100 100 75 95 100 100 49 100 98 94 100 100 68 90 95 61 100 99 98 100 97 82 88
FvNAC003_FvH4_1g12050.1
VviNAC23
Solyc02g084350.2.1_SlNAC017
ANAC030_VND7
VviNAC63
Solyc06g065410.2.1_SlNAC051
Solyc11g018660.1.1_SlNAC085
FvNAC112_FvH4_7g27750.1
Solyc03g083880.2.1_SlNAC026
Solyc06g034340.1.1_SlNAC046
VviNAC22
FvNAC047_FvH4_5g00350.1
Solyc08g079120.1.1_SlNAC072
VviNAC02
FvNAC007_FvH4_2g00240.1
VviNAC70
Solyc06g063430.1.1_SlNAC050
FvNAC024_FvH4_3g13550.1
VviNAC68
Solyc12g017400.1.1_SlNAC091
FvNAC100_FvH4_7g17540.1
FvNAC101_FvH4_7g17550.1
ANAC043_NST1
Solyc10g005010.2.1_SlNAC075
VviNAC49
FvNAC051_FvH4_5g10690.1
VviNAC24
Solyc08g008660.2.1_SlNAC068
ANAC012_NST3_SND1
100 100 100 100 100 100 100 90 100 90 100 84 50 85 100 100 100 97 100 100 100 100 64 100 100 93 95 91 100
FvNAC006_FvH4_1g27900.1
VviNAC61
ANAC046
FvNAC092_FvH4_6g48120.1
ANAC092_ORE1
ANAC059_ORS1
SlORE1S02_Solyc02g088180.2.1_SlNAC019
VviNAC11
FvNAC055_FvH4_5g14670.1
OsNAC2
VviNAC05
Solyc03g115850.2.1_SlNAC031
Solyc06g069710.2.1_SlNAC054
FvNAC075_FvH4_6g06070.1
FvNAC020_FvH4_3g03580.1
FvNAC019_FvH4_3g03540.1
FvNAC033_FvH4_3g19410.1
ANAC054_CUC1
ANAC098_CUC2
VviNAC16
NAM
Solyc07g062840.2.1_SlNAC062
FvNAC017_FvH4_2g36350.1
VviNAC65
Solyc08g006020.2.1_SlNAC066
Solyc08g074300.2.1_SlNAC070
FvNAC052_FvH4_5g12090.1
VviNAC06
Solyc12g036480.1.1_SlNAC092
Solyc06g069100.1.1_SlNAC053
FvNAC060_FvH4_5g25960.1
BL
VviNAC14
ANAC031_CUC3
FvNAC014_FvH4_2g21280.1
VviNAC56
Solyc06g008360.2.1_SlNAC045
Solyc09g025310.2.1_SlNAC074
FvNAC027_FvH4_3g16040.1
VviNAC33
Solyc07g066330.2.1_SlNAC065
ONAC011
ONAC106
93 100 95 100 100 95 100 100 58 59 87 66 100 100 100 100 100 88 100 63 64 71 100 100 87 100 99 93 93 100 59 70 100 100 100 59 100 87 48 99 100 100 63 100
FvNAC054_FvH4_5g14170.1
FvNAC053_FvH4_5g14080.1
FvNAC046_FvH4_4g31420.1
Solyc05g007550.1.1_SlNAC038
VviNAC27
VviNAC10
Solyc02g087920.2.1_SlNAC018
FvNAC093_FvH4_6g48740.1
FvNAC085_FvH4_6g38750.1
FvNAC023_FvH4_3g11860.1
FvNAC026_FvH4_3g15610.1
Solyc02g069960.2.1_SlNAC013
VviNAC28
VviNAC29
VviNAC30
VviNAC31
VviNAC32
VviNAC36
ANAC042_JUB1
Solyc05g021090.2.1_SlNAC041
Solyc07g045030.2.1_SlNAC058
FvNAC079_FvH4_6g19430.1
VviNAC62
Solyc09g010160.1.1_SlNAC073
FvNAC037_FvH4_3g25470.1
ANAC090
VviNAC46
VviNAC74
Solyc11g068620.1.1_SlNAC088
FvNAC011_FvH4_2g16180.1
VviNAC41
Solyc10g055760.1.1_SlNAC078
VviNAC04
Solyc02g061780.2.1_SlNAC007
FvNAC061_FvH4_5g27330.1
VviNAC40
Solyc01g102740.2.1_SlNAC004
100 100 83 81 91 100 28 100 99 97 99 100 50 93 100 100 48 48 60 73 89 100 100 100 100 83 100 83 91 93 94 100 100 99 100 100 28
FvNAC067_FvH4_5g30580.1
FvNAc068_FvH4_5g30600.1
MdNAC1
Solyc01g104900.2.1_SlNAC005
Solyc10g047060.1.1_SlNAC077
VviNAC58
VviNAC47
FvNAC042_FvH4_4g23130.1
VviNAC01
ANAC083_VNI2
Solyc01g009860.2.1_SlNAC001
FvNAC049_FvH4_5g09000.1
VviNAC07
Solyc03g097650.2.1_SlNAC027
FvNAC095_FvH4_6g54000.1
VviNAC73
FvNAC090_FvH4_6g46670.1
FvNAC091_FvH4_6g47070.1
100 100 92 100 91 100 95 83 42 99 100 99 99 45 99 100 57
FvNAC004_FvH4_1g25150.1
ANAC081_ATAF2
SlNAC1_Solyc04g009440.2.1_SlNAC033
VviNAC39
VviNAC08
ANAC032
SlNAC4_Solyc11g017470.1.1_SlNAC084
Solyc06g060230.2.1_SlNAC047
ANAC002_ATAF1
FvNAC015_FvH4_2g27430.1
HvSNAC1
VviNAC44
FvNAC034_FvH4_3g20690.1
VviNAC17
Solyc07g063410.2.1_SlNAC063
Solyc12g013620.1.1_SlNAC090
ANAC019
ANAC055
ANAC072
93 100 95 92 67 75 61 100 100 100 100 29 100 98 93 93 92 100 100 49
FvNAC078_FvH4_6g17240.1
FvNAC080_FvH4_6g23460.1
FvNAC081_FvH4_6g23470.1
FvNAC039_FvH4_3g28570.1
FvNAC064_FvH4_5g29430.1
VviNAC43
VviNAC66
Solyc10g083450.1.1_SlNAC080
Solyc11g065540.1.1_SlNAC087
Solyc07g006840.1.1_SlNAC057
FvNAC077_FvH4_6g15670.1
VviNAC45
FvNAC040_FvH4_3g32720.1
VviNAC42
89 100 100 56 99 100 100 100 72 49 100 100 100
FvNAC045_FvH4_4g31070.1
CmNAC60
GhNAP
VviNAC26
ANAC029_AtNAP
SlNAP2
Solyc04g005610.2.1_SlNAC032
Solyc05g007770.2.1_SlNAC039
OsNAP
SiNAC1
ANAC047_SHG
VviNAC60
FvNAC021_FvH4_3g04630.1
VviNAC03
NOR_Solyc10g006880.2.1
NOR-like 1_Solyc07g063420.2.1
VviNAC18
FvNAC035_FvH4_3g20700.1
PpNAC1
ANAC056_AT3G15510_NARS1
ANAC018_AtNAM
62 72 98 76 80 100 100 100 99 96 69 100 99 100 100 100 88 100 89 100 89 100
Pp3c8_6080V3.1_P.patens
0.9
